# Progressive changes in RNA dynamics after acute PAF1 loss

**DOI:** 10.64898/2026.12.10.773063

**Authors:** Alex M. Francette, Manaswini Kanaparthy

## Abstract

Transcription elongation factors accompany RNA polymerase II (RNAPII) across protein-coding genes and regulate co-transcriptional processes. The PAF1 complex (PAF1C) has been ascribed diverse functions, including regulation of RNAPII pause release, elongation rate, processivity and 3′-end processing, but little is known about how it shapes the output of polyadenylated transcripts, their decay and localization over time. Here, we deplete PAF1, a core PAF1C subunit, in DLD-1 cells to track the production of new polyadenylated RNA, the decay of pre-existing RNA, and the subcellular distribution of poly(A) RNA over 48 hours. Within hours, abundance of newly made RNA falls by ∼40% across both short and long genes, a loss that an initiation defect alone cannot explain and that may reflect a defect at or after transcript completion. Decay of pre-existing RNA then appears to slow transiently, while total RNA per cell stays near vehicle levels. A length-dependent loss, the signature of reduced processivity, emerges only after a delay. Alternative polyadenylation suggests at least two mechanisms acting at different times: early shifts towards upstream sites, mostly intragenic and near the transcription start site, and later shifts downstream. Poly(A) RNA becomes more nuclear and speckle-enriched only after prolonged depletion, mainly through loss of cytoplasmic signal, and gained intronic isoforms are not preferentially retained in the nucleus. Together, these results separate an immediate loss of polyadenylated output from slower effects of PAF1C loss on processivity, 3′-end choice and RNA localization, and help reconcile conflicting reports of PAF1C’s role in maintaining RNAPII processivity.

## Introduction

Transcription elongation factors travel with RNA Polymerase II (RNAPII) and regulate co-transcriptional processes. The PAF1 Complex (PAF1C; PAF1, CTR9, CDC73, LEO1, RTF1 and WDR61) has many roles, several with clear structural bases (Vos et al. 2018; Xie et al. 2018; Deng et al. 2018; Francette et al. 2026, 2021), including histone H2B monoubiquitylation (Ng et al. 2003; Wood et al. 2003; Kim et al. 2009; Van Oss et al. 2016; Chen et al. 2021; Fetian et al. 2023), coordination with chromatin remodelers (Simic et al. 2003; Warner et al. 2007; Tripplehorn et al. 2025), modulation of RNAPII elongation rate (Hou et al. 2019; Vos et al. 2020; Žumer et al. 2021; Francette and Arndt 2024), and activation of CDK12/13 kinases (Lopez Martinez et al. 2025). Other phenotypes of PAF1C loss, including reduced RNAPII processivity (Hou et al. 2019; Wang et al. 2022; Francette and Arndt 2024), altered promoter-proximal pause release (Chen et al. 2015; Yu et al. 2015; Aoi et al. 2022), and reduced transcript synthesis (Hou et al. 2019; Wang et al. 2022; Francette and Arndt 2024; Žumer et al. 2021), lack a clear mechanism. Acute PAF1C depletion modestly changes RNAPII flux over gene bodies (Žumer et al. 2021; Wang et al. 2022), and PAF1C loss changes RNA-processing isoforms (Yang et al. 2016; Parast et al. 2025), but how PAF1C shapes the output of polyadenylated RNA remains unknown.

PAF1C has also been linked to 3′-end formation. It interacts with the cleavage and polyadenylation machinery (CPSF and CstF) (Rozenblatt-Rosen et al. 2009; Nagaike et al. 2011; Hou et al. 2019), but whether the termination defects seen upon its loss (Penheiter et al. 2005; Nordick et al. 2008; Hou et al. 2019) reflect direct action of PAF1C is unclear. Knockdown of Paf1 or Cdc73 in mouse C2C12 myoblasts shortens 3′ UTRs and activates cryptic cleavage and polyadenylation (CPA) sites near the transcription start site (TSS) (Yang et al. 2016), and PAF1C knockdown in human cells increases intronic polyadenylation (Kowalski et al. 2024). These steady-state measurements after days of depletion leave the timing of alternative polyadenylation (APA) and the contribution of RNA stability unexplored.

PAF1C may also affect where its transcripts go. PAF1C knockdown in human cells lowered both 3′ cleavage and mRNA export (Nagaike et al. 2011), and transcripts of Paf1-enriched genes are retained in the nucleus of *paf1Δ* yeast cells (Fischl et al. 2017). Because PAF1C was absent for days in both studies, it is unclear whether its loss retains RNA in the nucleus directly, or whether the APA isoforms it produces are themselves retained. Retention can be read out as poly(A) RNA accumulating in the nucleus and, when export is blocked, in nuclear speckles (Wang et al. 2018a). Here, we ask how PAF1C regulates the production of polyadenylated RNA, in what order defects in RNAPII processivity, APA, synthesis, and transcript abundance arise after its loss, how its loss alters the stability of existing RNA, and whether it mislocalizes RNA in ways that could limit mRNA access to translation.

We depleted PAF1, a core subunit of PAF1C (Deng et al. 2018; Xie et al. 2018), with the Auxin Inducible Degron (AID) system (Nishimura et al. 2009; Natsume et al. 2016) in DLD-1 cells for up to 48 h and followed new and pre-existing RNA per cell. PAF1 loss immediately reduces polyadenylated output from RNAPII already engaged on genes, followed by an apparent transient stabilization of pre-existing mRNA. The processivity defect is cumulative, APA changes rise in two waves, and poly(A) RNA becomes modestly more nuclear only by 48 h, mainly through cytoplasmic loss, without preferential nuclear retention of the isoforms gained.

## Results

### PAF1 loss alters poly(A) RNA distribution and speckle-core enrichment at late time points

We first asked whether PAF1 loss retains poly(A) RNA in the nucleus or in nuclear speckles. We imaged poly(A) RNA after depleting AID-tagged PAF1 in a previously validated DLD-1 cell line (Aoi et al. 2022) (still detectable at 1 h, depleted by 1.5 h and through 48 h; Fig. 1A), using SRRM2 to label nuclear speckles (Ilık et al. 2020). We then scored poly(A) density in the nucleus relative to the perinuclear cytoplasm and its concentration in SRRM2-rich speckle cores (speckle-core poly(A); Fig. 1B; Supplemental Fig. S1A). At 4 h, neither the nuclear:cytoplasmic ratio (0.91x of vehicle) nor speckle-core poly(A) (1.00x) had significantly changed. By 48 h both significantly rose (1.37x, Fig. 1C; 1.17x, Fig. 1D). The nuclear:cytoplasmic ratio increased mainly because cytoplasmic poly(A) fell (−22%; nuclear +6%; Supplemental Fig. S1B), while the core enrichment of SRRM2 itself, a control for speckle condensation, did not rise significantly (1.10x; Fig. 1D).

**Figure 1.**
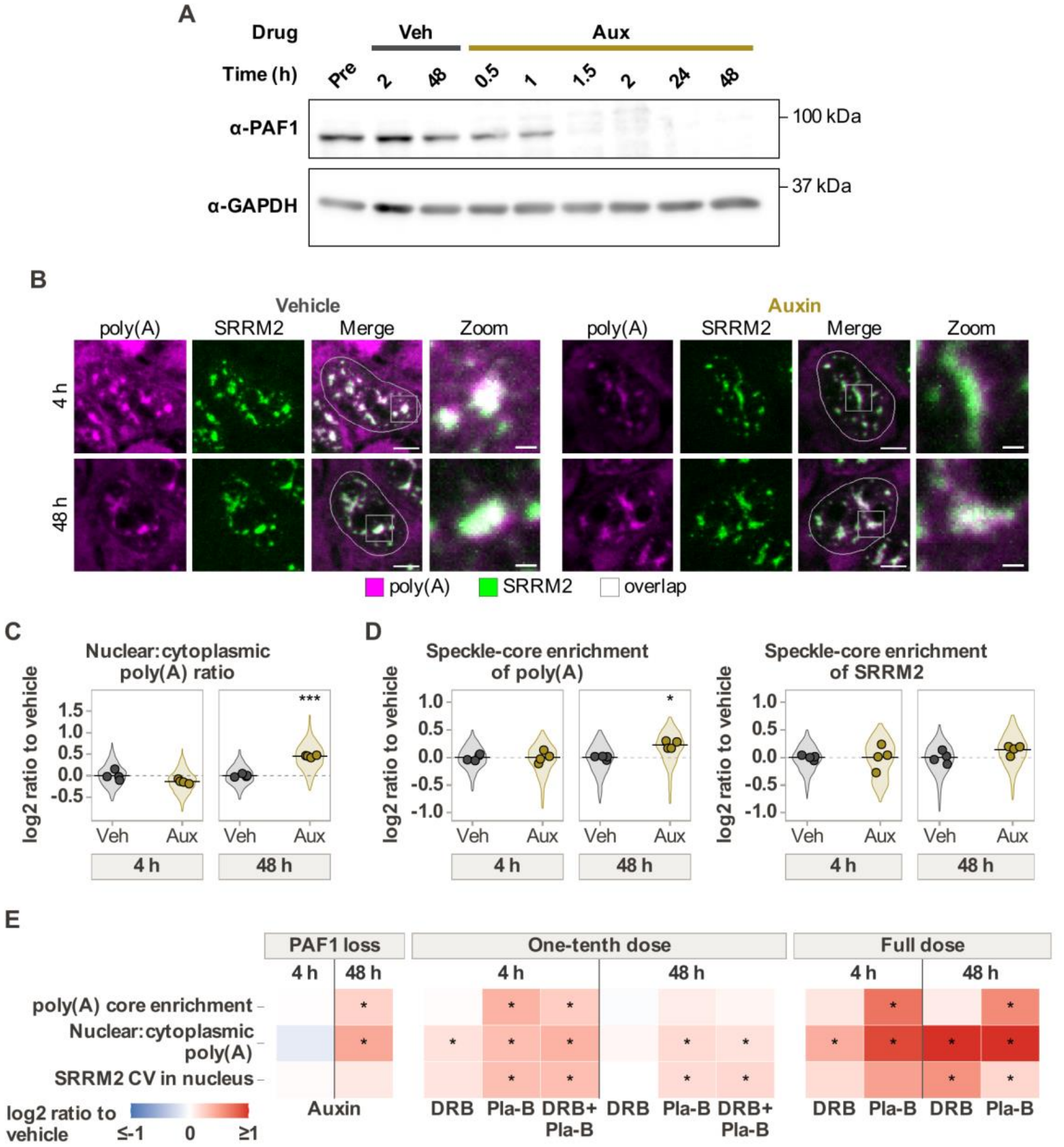
Nuclear:cytoplasmic poly(A) RNA concentration rises 48 h after PAF1 loss. (*A*) Immunoblot of PAF1 in PAF1-AID after addition of ethanol or auxin (500 μM). (*B*) Representative nuclei after 4 h or 48 h of vehicle or auxin: poly(A) RNA (oligo(dT) FISH, magenta), SRRM2 (green), merge (overlap, white; white line, nuclear outline) and zoom. Scale bars, 5 µm and 1 µm. (*C*) Nuclear:cytoplasmic poly(A) ratio (Supplemental Fig. S1A). (*D*) Speckle-core poly(A) (*left*) and SRRM2 (*right*): mean signal in the SRRM2-high core (the brightest 10% of SRRM2 pixels) relative to the rest of the nucleus. In *C* and *D*, violins, nuclei; circles, replicate-well medians (*n* = 4 wells per arm); bars, means. (*E*) Log2 ratio to vehicle of speckle-core poly(A), nuclear:cytoplasmic poly(A) and SRRM2 CV in the nucleus (coefficient of variation of SRRM2 intensity across nuclear pixels) after auxin in PAF1-AID cells, or DRB or Pla-B in wild-type cells at full dose (100 µM and 25 nM) or 1/10^th^ dose, or both at 1/10^th^ dose (*n* = 4 wells per arm). Statistics (*C*-*E*): Welch’s *t*-test on log2 replicate medians against the same-day vehicle, Benjamini-Hochberg-adjusted with Supplemental Fig. S1; (*) q < 0.05, (**) q < 0.01, (***) q < 0.001 (in *E*, one mark for any q < 0.05).

Direct inhibition of transcription with DRB (Chodosh et al. 1989; Marshall and Price 1995) or of splicing with pladienolide B (Pla-B; Kotake et al. 2007) in wild-type cells raised the ratio by 4 h, at full dose (100 µM DRB, +34%; 25 nM Pla-B, +88%; by 48 h log2 +2.17 to +3.27 vs +0.45 for auxin, although viability likely suffers) and at one tenth dose (+11%; +27%; Fig. 1E, Supplemental Fig. S1C,D). Thus, we conclude that PAF1 loss changes the nuclear:cytoplasmic balance of poly(A) late and moderately, with a timing distinct from direct inhibition of transcription or splicing.

### Progressive labeling separates new and old RNA populations per-cell after PAF1 depletion

To time the presentation of defects in the output of poly(A) RNA, we added 4-thiouridine (4sU) together with auxin or vehicle and harvested RNA at 0, 2, 4, 8, 12, 24, and 48 h for SLAM-seq (Fig. 2A), a method in which 4sU in labeled RNA is read as a T>C conversion (Herzog et al. 2017). Subsequent 3′-end sequencing measured new and pre-existing poly(A) RNA. Labeled (new) RNA was therefore made after auxin addition and unlabeled (old) RNA before it. We scaled RNA to a yeast spike-in and to cell number from a matched growth experiment to give RNA per cell and permit detection of global shifts in abundance (Supplemental Fig. S2A-C).

**Figure 2.**
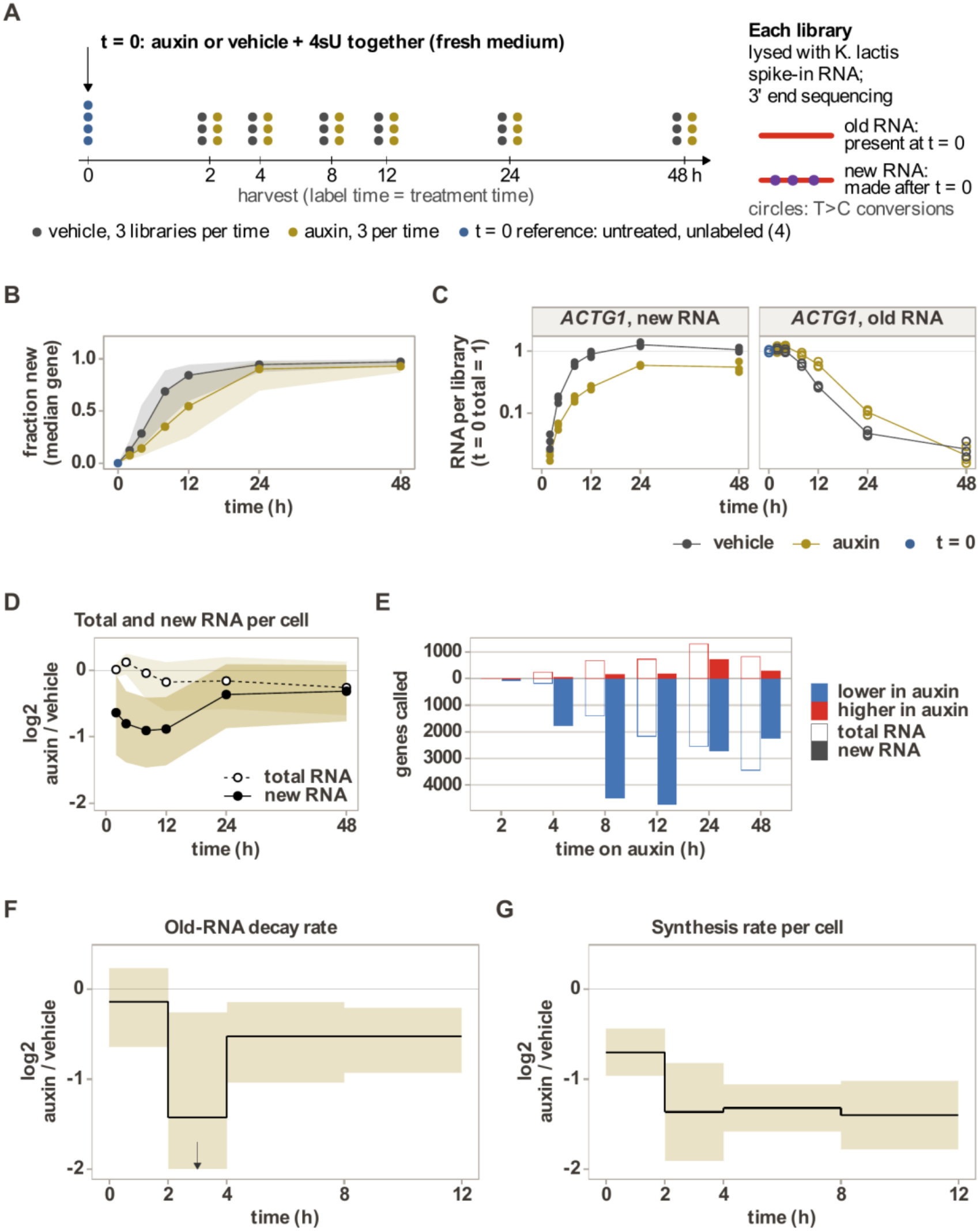
PAF1 loss lowers synthesis immediately and decay appears to slow transiently. (*A*) SLAM-seq design: auxin or vehicle with 4sU at t = 0, harvests at 2, 4, 8, 12, 24 and 48 h (three wells per arm and harvest), and four unlabeled t = 0 libraries as reference; new RNA carries T-to-C conversions (circles). (*B*) Fraction new per gene for genes measured at every harvest (vehicle 8,479, auxin 7,673 genes). Line, median gene; ribbon, interquartile range. (*C*) New and old RNA per library of *ACTG1*, relative to the t = 0 libraries. Points, libraries; lines, arm means. (*D*) Log2 fold-change in new and total RNA per cell (line, median gene; ribbon, interquartile range). (*E*) Genes differentially expressed per cell in new RNA (filled bars; 9,478 tested) or total RNA (open bars; 9,857 tested) (DESeq2, Benjamini-Hochberg q < 0.05). (*F*) Auxin/vehicle ratio of the old-RNA decay rate constant per interval (3,989-6,455 genes). (*G*) Synthesis rate per cell, auxin/vehicle, per interval (median of 6,476 genes). In *F* and *G*, step lines are estimates; ribbons, 95% intervals (delete-one-library jackknife).

New RNA carried T>C conversions at 2.3–6.1% per T, at least 12-fold the background of unlabeled libraries (Supplemental Fig. S3A) and similar to mouse embryonic stem cells (Herzog et al. 2017). Since 4sU incorporation builds up gradually, a single labeled rate partly counts lightly labeled new RNA as old (Ietswaart et al. 2024; Berg et al. 2024), so we estimated the fraction of new reads with a binomial mixture model (Jürges et al. 2018; Vock and Simon 2023) that allows two labeled rates, which better fit each library (Methods; Supplemental Fig. S3B) and recovered known rates in simulations (Supplemental Fig. S3C). Every library from 8 h of labeling on was best fit by two labeled populations, with the second population estimated to be smaller at 2-4 h (Supplemental Fig. S3D). Auxin libraries took up less 4sU, which could mimic lower synthesis and slower decay, but simulations with the measured uptake of each arm (auxin or vehicle) and equal true rates of synthesis and decay gave auxin/vehicle ratios within 2% of 1 (Supplemental Fig. S3E).

### PAF1 depletion immediately reduces poly(A) RNA synthesis and appears to transiently stabilize pre-existing mRNA

The fraction of new RNA rose more slowly in auxin (median gene 55% vs 84% new at 12 h; Fig. 2B). Newly made RNA per cell (fraction new x RNA per cell), calculated without assuming a steady state (Fig. 2C), fell immediately (36% lower by 2 h and 43-47% lower at 4-12 h), whereas total RNA remained roughly constant (0.84-1.09x vehicle per cell; Fig. 2D), indicating that the loss of synthesis was buffered (Haimovich et al. 2013; Sun et al. 2013; Berry et al. 2022). Differential expression analysis (Love et al. 2014) called overwhelmingly more genes down than up in new RNA (4,732 vs 181 at 12 h; Fig. 2E), but a far smaller imbalance in total RNA (2,169 vs 725), suggesting that post-transcriptional mechanisms maintain pre-existing RNA per cell, by stabilization or slower dilution through division.

Because cell division divides old RNA between daughter cells nondestructively, we estimated decay from the spike-in scaled old RNA in each well, so that the slower growth of auxin-treated cells (Supplemental Fig. S2B) cannot appear as slower decay (Methods; Fig. 2F). Vehicle rates matched published half-lives compiled across cell lines in RNADecayCafe (median half-life 5.3 h, against 6.0 h averaged across cell lines; Spearman ρ = 0.76; Supplemental Fig. S4A; Vock et al. 2026). In auxin, decay of old RNA was not clearly changed over the first 2 h (auxin/vehicle decay-rate ratio 0.91) but slowed over 2-4 h (0.37), then partially recovered (0.70 over both 4-8 and 8-12 h; Fig. 2F). Even without fitting decay rates, rapidly turned over genes retained more old RNA in auxin, relative to vehicle, than stable genes, as expected for global stabilization, and the transient slowdown held across stability classes while each remained measurable (Supplemental Fig. S4B,C).

Synthesis per cell, estimated as the RNA gained plus the RNA expected to have decayed (Fig. 2G), was 0.62x vehicle in the first 2 h and roughly 0.4x over 2-12 h (rates are not estimated beyond 12 h, when old RNA becomes scarce). Changes in decay per gene did not correlate with changes in synthesis (Pearson r -0.02 to 0.03; Supplemental Fig. S4D), so the slower decay is a broad change rather than gene-specific compensation.

Genes first called down in total RNA within 4 h (179 of 4,974) had short half-lives (median 2.3 h in vehicle and 1.4 h in published data; Supplemental Fig. S5A; Vock et al. 2026), as expected if the transcripts that turn over fastest are lost first, whereas the 242 genes called up within 4 h were insulated from the loss of new RNA, suggesting that they were stabilized. Only 18 genes increased new RNA ≥ 2-fold at 4 h, including the immediate-early genes *FOS* and *HBEGF* (Supplemental Fig. S5B; Supplemental Table S1), consistent with reports that PAF1 loss can increase pause release at some genes (Chen et al. 2015; Aoi et al. 2022), although some may respond to auxin itself.

### RNAPII processivity defect emerges hours after loss of PAF1C

The stage of transcription impaired by PAF1 loss should determine how new RNA at gene 3′ ends changes over time (Fig. 3A). From the run-off of RNAPII after flavopiridol in published PRO-seq of DLD-1 cells depleted of PAF1 for 3 h, one library per condition (Wang et al. 2022), we estimated elongation rates of 2.25 kb/min with and 1.67 kb/min without PAF1C, a 26% reduction (Fig. 3B), within the published range of about 1.25 to 3.8 kb/min (Singh and Padgett 2009; Fuchs et al. 2014; Veloso et al. 2014) and similar to the slowing after Paf1 loss in mouse cells (Hou et al. 2019). Because PAF1 is lost by 1.5 h (Fig. 1A) and its remaining occupancy at 2 h shows no relative enrichment toward the 3′ ends of long genes (Supplemental Fig. S6A; Aoi et al. 2022), arguing that elongating RNAPII does not retain PAF1, we treated depletion of PAF1 as affecting both initiating and elongating RNAPII.

**Figure 3.**
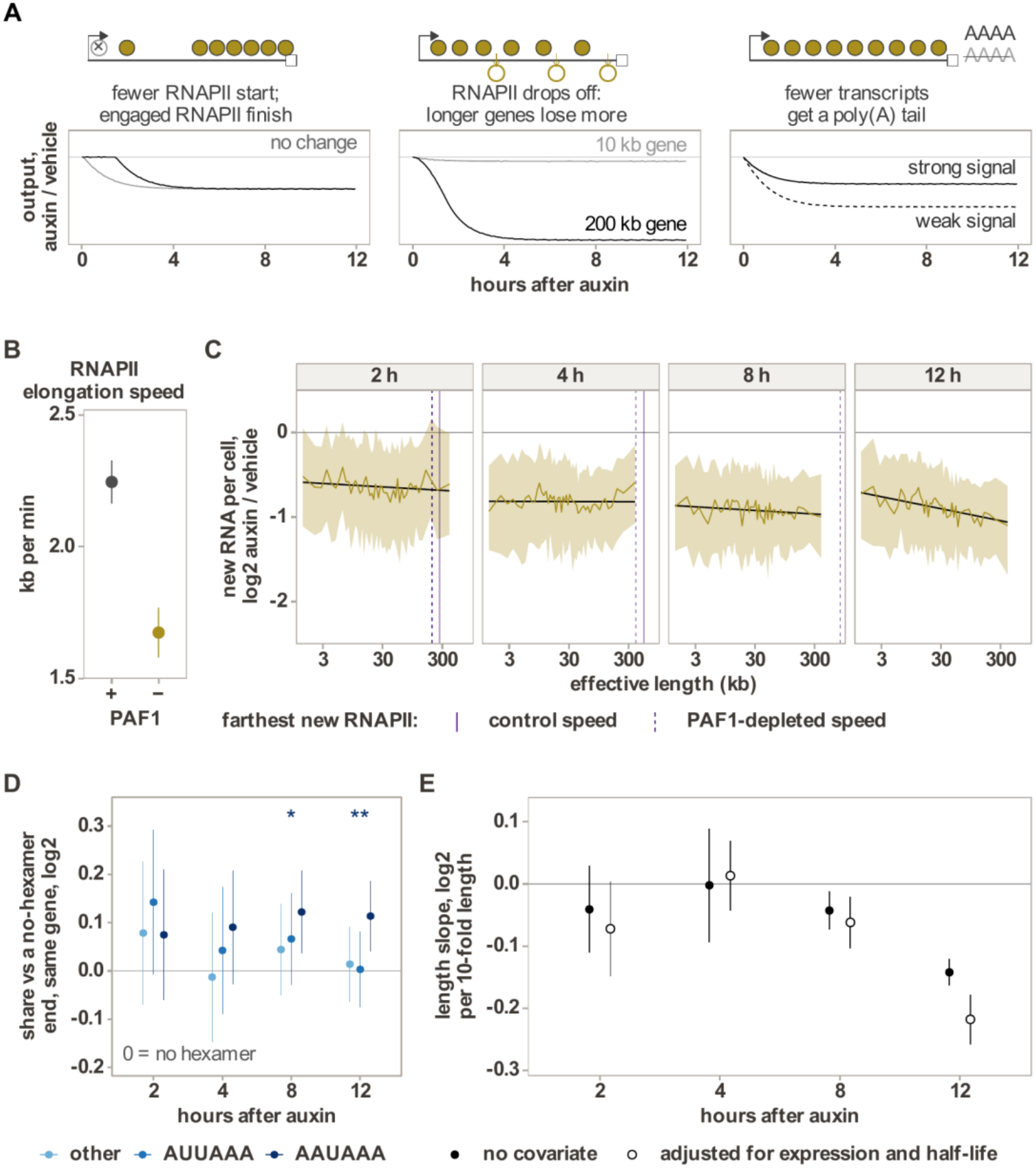
Upon PAF1 loss, newly made RNA falls at once, then more so in long genes. (*A*) Hypothesized defects. *Top, models (open* box, poly(A) signal; gold circles, transcribing RNAPII; open circles, prematurely terminated RNAPII; struck-through AAAA, malformed poly(A) tail). *Bottom*, predicted full-length output, auxin/vehicle, of a 10 kb (gray) and a 200 kb (black) gene; dashed, weak poly(A) signal; illustrative parameters (Supplemental Methods). (*B*) RNAPII elongation speed from flavopiridol run-off in published PRO-seq of DLD-1 cells with PAF1 present (+, dark gray) or depleted by dTAG (−, gold) (Wang et al. 2022). Points, estimates; bars, 95% gene-bootstrap intervals (one library per condition). (*C*) New RNA per cell, log2 auxin/vehicle, across effective length (TSS to main 3′ end; 8,710-9,175 genes per harvest). Gold line, medians of 50 length bins; band, interquartile range; black line, linear fit. Purple lines, the farthest that RNAPII started at auxin addition can have traveled by the harvest at the control (solid, 2.25 kb/min) and PAF1-depleted (dashed, 1.67 kb/min) speeds of B. (*D*) Usage share of 3′ ends in the gene’s main last exon, in new RNA, by poly(A)-signal hexamer, log2 auxin/vehicle, relative to main-last-exon ends without a hexamer in the same gene (2,149-2,673 genes per harvest). Bars, 95% intervals; (*) q < 0.05, (**) q < 0.01 (permutation test, Benjamini-Hochberg-adjusted). (*E*) Slope of new RNA per cell on log10 effective length per harvest (0, no length dependence). Points, estimates; bars, 95% intervals (delete-one-library jackknife); open points, adjusted for vehicle expression and mRNA half-life.

If synthesis were lost through an initiation or promoter-proximal defect (Chen et al. 2015; Yu et al. 2015; Aoi et al. 2022), the loss would reach the 3′ end of a transcript only after RNAPII had transcribed the gene, so poly(A) output of longer genes would be protected until the wave front of perturbed initiation reached their termini, and shorter genes would change first (Fig. 3A, left). Conservatively assuming the pre-depletion RNAPII speed and a 5′ perturbation starting at the TSS at the moment of auxin addition, at least 230 of the 9,040 genes measured at 2 h are longer than the 270 kb RNAPII could transcribe in two hours (Fig. 3C). If instead synthesis were lost through an RNAPII processivity defect (Hou et al. 2019; Wang et al. 2022; Francette and Arndt 2024), every base pair transcribed would add to the cumulative hazard of premature termination, so longer genes would progressively lose more RNAPII at their 3′ ends; if this were the only defect, the length-dependent loss would emerge quickly, saturate, and then remain stationary (Fig. 3A, middle). A defect in cleavage and polyadenylation (Rozenblatt-Rosen et al. 2009; Nagaike et al. 2011; Yang et al. 2016; Kowalski et al. 2024) would have no length dependence, affecting short and long genes alike, although sites with weak cleavage signals might depend more on PAF1C (Sheets et al. 1990; Beaudoing et al. 2000).

By 2 h, genes longer than 270 kb, beyond the reach of any RNAPII that initiated after auxin addition, had lost as much new RNA as genes shorter than 4.5 kb (the shortest tenth; difference -0.07 log2; Fig. 3C), so the early loss cannot be explained by an initiation defect alone, although additional 5′ proximal defects are not ruled out, and equal loss does not necessarily mean one shared mechanism.

Within genes with several 3′ ends in the main last exon, the ends containing a canonical cleavage and polyadenylation signal hexamer (AAUAAA or AUUAAA; Proudfoot and Brownlee 1976; Beaudoing et al. 2000) lost less usage than ends without one, as predicted if weak sites depend more on PAF1C. This effect was significant from 8 h (AAUAAA vs no-hexamer +0.12 log2 at 8 h; +0.11 at 12 h) and trended the same at 2 and 4 h (+0.07 and +0.09; Fig. 3D). Together, the length-independent early loss may reflect slower elongation of RNAPII already engaged on genes (Fig. 3B), a defect at or after transcript completion, such as failure to use the site or malformed 3′ ends that make transcripts unstable, or both.

A dependence on gene length appeared only by 8 h (slope per 10-fold length −0.04 log2) and deepened by 12 h (−0.13; Fig. 3E), persisting after adjustment for expression and half-life (−0.06 and -0.22), well after RNAPII that started at auxin addition would have crossed nearly every gene. The processivity defect thus appears to build up over hours rather than arise immediately. Our reanalysis of published data in the same DLD-1 background (PAF1 dTAG degron, 3 h; Wang et al. 2022) likewise places the early change in RNAPII flux in the first ∼40 kb of long genes, with no further loss beyond 80 kb (Supplemental Fig. S6B), so neither the AID nor the dTAG system shows an immediate processivity defect.

### APA changes after PAF1 loss point to distinct mechanisms

To test whether PAF1-dependent APA arises at once, as expected for a single direct mechanism, we annotated poly(A) sites from our data, PolyA_DB v3 (Wang et al. 2018b), and PolyASite 2.0 (Herrmann et al. 2020) databases (Methods; Fig. 4A) and called changes in site usage within genes in new RNA with DEXSeq (Anders et al. 2012) (2,502 differential usage calls in 1,636 of the 7,306 genes tested at one or more harvests). Read-through beyond 2 kb (Vilborg et al. 2015) is not measured. A gene’s main 3′ end is its most-used site in the last exon of its MANE Select transcript.

**Figure 4.**
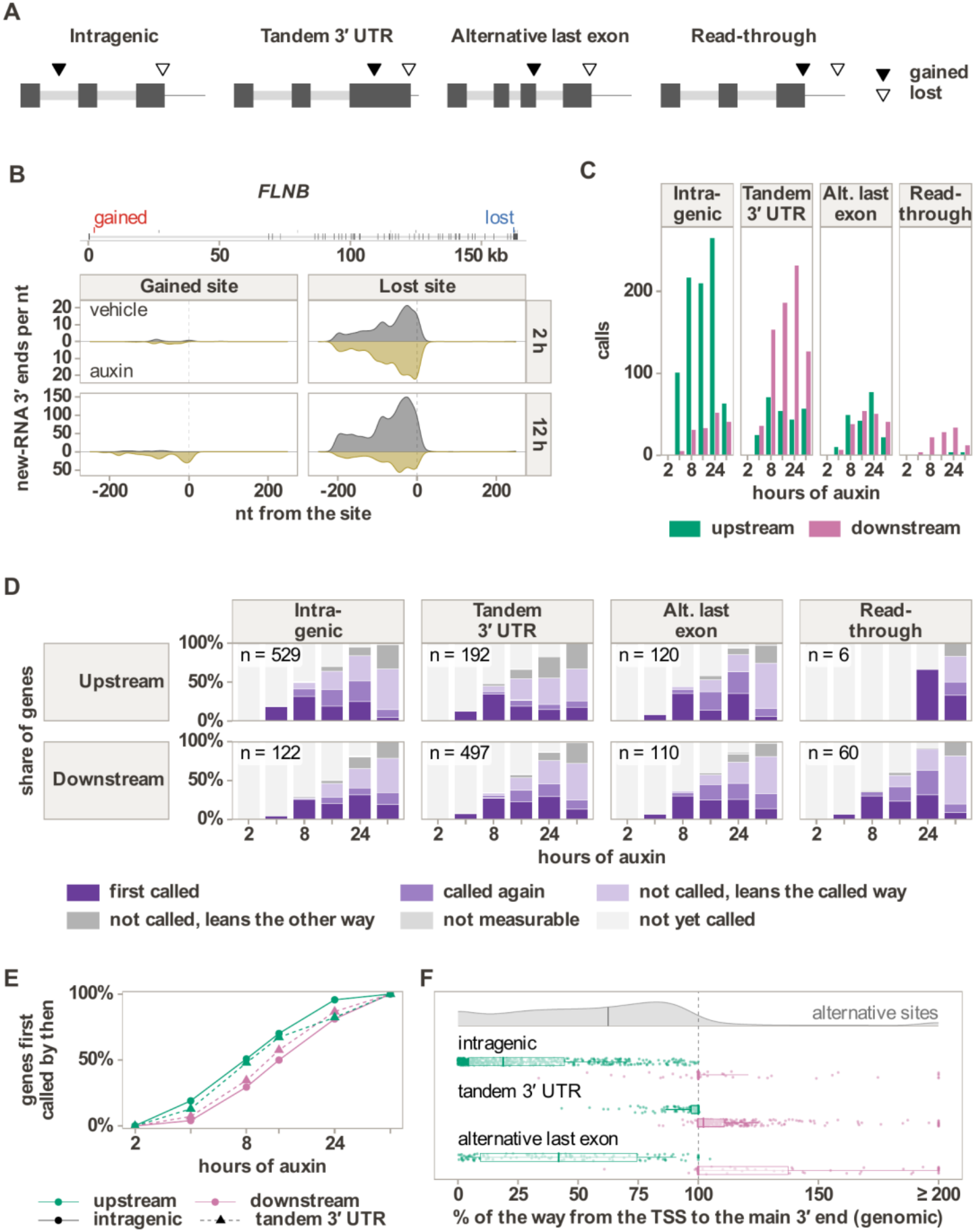
PAF1 loss shifts 3′-ends on two timescales. (*A*) Alternative polyadenylation (APA) event types. (*B*) 3′ ends of new-RNA reads of *FLNB* at its gained (red) and lost (blue) sites at 2 and 12 h (top, MANE Select transcript; bottom, spike-in scaled reads within 250 nt of each site, vehicle above and auxin below the axis). (*C*) New-RNA APA calls per harvest (2,502 calls in 1,636 genes; DEXSeq, q < 0.05), by event type and direction of the gained relative to the lost site. (*D*) Genes by event type (columns) and direction (rows) of their first call. (*E*) Cumulative share of genes first called by each harvest, for intragenic (651 genes) and tandem 3′ UTR (689 genes) events. (*F*) Position of gained sites as a percentage of the distance from the TSS to the main 3′ end (1,538 genes); direction is relative to the lost site. Gray, all expressed site groups outside the main last exon (*n* = 1,647).

In *FLNB*, for example, new RNA shifted toward an intronic site 2.3 kb from the TSS, whose share was 27x that in vehicle by 12 h (Fig. 4B; Supplemental Fig. S7A). Shifts were detectable from 4 h (188 calls). Over 48 h, upstream and downstream calls were similar overall (1,316 and 1,186) but not within classes: intragenic events were mostly upstream (857 vs 162), tandem 3′ UTR events mostly downstream (251 vs 733), and read-through shifts predominantly downstream (100/108; Fig. 4C). Sites that shifted usually kept the same direction (Fig. 4D) over time. Notably, isoform ratios in new RNA also reflect isoform-specific decay, not only site choice.

These shifts are unlikely to account for most of the loss of synthesis. Most were true shifts, with the gained site used more per cell and the lost site less, but genes with the largest losses at the main 3′ end gained least at the new site (Spearman ρ +0.47 to +0.52; Supplemental Fig. S7B), the opposite of what diversion to upstream sites would predict. Moreover, the share of new reads ending upstream of the main 3′ end rose by only 10.0% by 4 h in upstream-shifted genes and 3.2% in genes never called, far less than the 38-62% loss in synthesis per cell, and downstream gains came later and were smaller (+3.8 points at 12 h; Supplemental Fig. S7C). Intragenic products that are not polyadenylated or are rapidly degraded would, however, escape 3′-end sequencing.

The onset of upstream and downstream APA shifts was asynchronous (Fig. 4E). About half of the upstream shifts were called by 8 h (51% of intragenic and 48% of tandem 3′ UTR genes), whereas downstream shifts took 12 h to reach a similar proportion (50% and 58%). As reported previously, upstream intragenic gains lay near the 5′ end of each gene (median 18% from TSS to the main 3′ end; Fig. 4F; Yang et al. 2016), and only 72 of 1,636 genes shifted in both directions. The later wave coincides with altered mRNA supply of 3′-processing factors or PAF1C subunits by 8 h (21 of 28 examined), although no more than in expression-matched random genes (Supplemental Fig. S7D). We interpret these data to indicate at least two mechanisms: early upstream shifts to TSS-proximal intragenic sites, and later downstream shifts toward or past the main 3′ end (Fig. 4F) in a largely different set of genes.

### APA isoforms gained after PAF1 loss are not preferentially retained in the nucleus

Imaging bulk poly(A) cannot show how individual transcripts, including the APA isoforms gained after PAF1 loss, partition within the cell. To test for immediate, transcript-specific changes in nuclear retention, we depleted PAF1 for 4 h, then labeled with 4sU for 0, 1, or 2 h before nuclear and cytoplasmic fractionation (two dishes per arm and label time; Fig. 5A). The fractions were well separated: the nuclear-retained lncRNAs *MALAT1* and *NEAT1* (Hutchinson et al. 2007) were 91- and 31-fold more abundant in the nuclear fraction (Supplemental Fig. S8A,B). Auxin–vehicle comparisons of new RNA use the 2 h label, because after 1 h much of the cytoplasmic new RNA was label background (Supplemental Methods).

**Figure 5.**
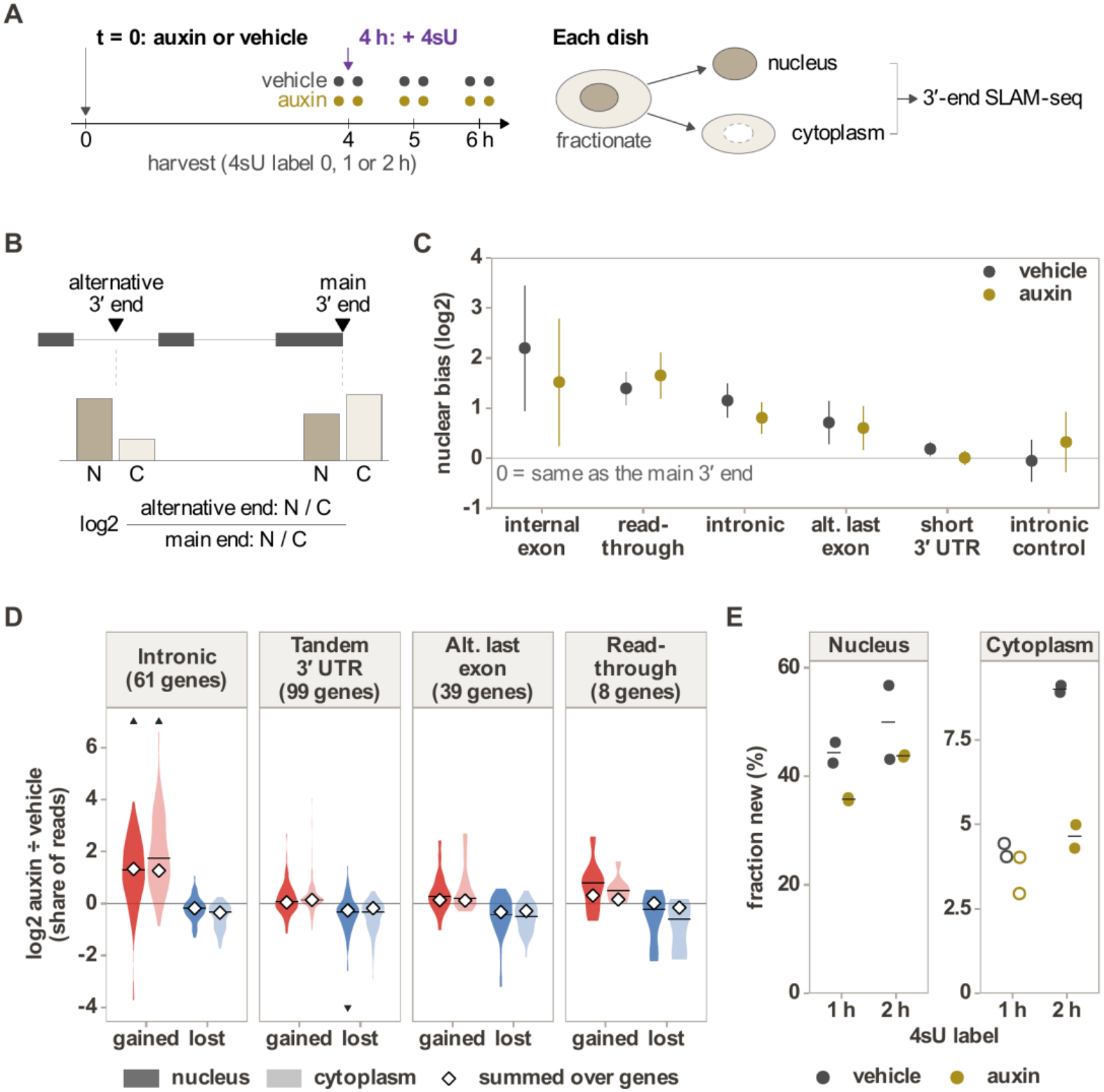
Gained intronic isoforms are not preferentially retained in the nucleus. (*A*) Fractionation design. (*B*) Nuclear bias calculation. (*C*) Nuclear bias of alternative 3′-end isoforms in new RNA after a 2 h label, relative to the main 3′ end (short 3′ UTR, relative to the long 3′ UTR; control, another intronic site). Bars, 95% intervals; 0, distributed like the main 3′ end; 1, twice as nuclear. (*D*) Fold-change in the share of reads at gained and lost sites for genes with an early total-RNA APA call (4 or 8 h; Supplemental Methods): intronic (61 genes), tandem 3′ UTR (99), alternative last exon (39) and read-through (8). Line, median gene; diamond, reads summed over genes; triangles, genes without reads at the site in one arm. (*E*) Fraction new RNA by compartment. Points, dishes; bars, arm means of filled points; open points, the cytoplasm of dishes labeled for 1 h (both arms), whose cytoplasmic new RNA is 22–41% label background; used in no comparison.

We defined the nuclear bias of an isoform as its nuclear to cytoplasmic new RNA relative to that of the gene’s main 3′-end isoform in the same dish (Fig. 5B), so that library depth and gene expression cancel. Intronic isoforms were 2.2-fold more nuclear than main isoforms in vehicle (log2 1.15), and auxin made them, if anything, less nuclear (−0.35; 95% interval -0.69 to 0.00; Fig. 5C); nuclear bias did not clearly change for other isoform types.

Gained intronic isoforms rose similarly in both compartments (2.5- and 2.4-fold; 61 genes; Fig. 5D), and 176 of the 207 genes with an early APA call in the time course (85%) shifted toward the gained site in both fractions (Supplemental Fig. S8C). The smaller share of new RNA in the cytoplasm of auxin dishes (0.52-fold of vehicle after a 2 h label, vs 0.88-fold in the nucleus; Fig. 5E) is expected from the earlier fall in synthesis (Fig. 2G), because the cytoplasm is still stocked with older RNA, even at an unchanged export rate. Acute loss of PAF1 therefore does not cause marked nuclear retention of RNA, and the APA isoforms gained are not preferentially retained in the nucleus.

## Discussion

By following new and pre-existing RNA per cell from the first hours of PAF1 loss, we could place its consequences in order (Fig. 6).

**Figure 6.**
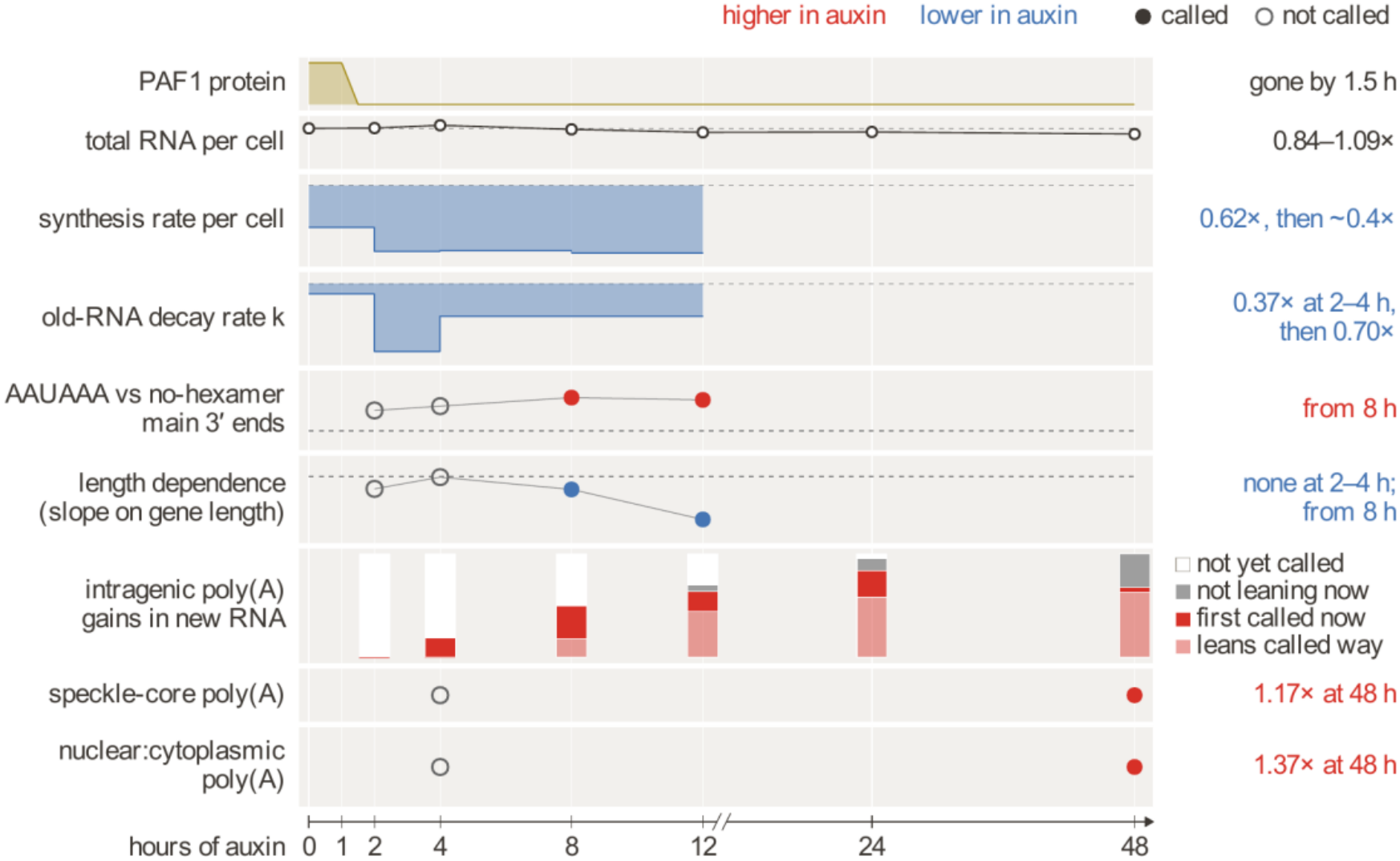
Order of changes after PAF1 loss for PAF1 protein, total RNA per cell, RNA synthesis, old-RNA decay, main-last-exon ends with AAUAAA vs no hexamer, gene-length dependence, intragenic poly(A) gains in new RNA, and speckle-core and nuclear:cytoplasmic poly(A) at 4 and 48 h. Values are auxin/vehicle (Figs. 1–4); colors mark changes higher or lower in auxin and called or not-called states.

### RNA localization and export

Nuclear and speckle retention of poly(A) RNA is the classic sign of an export defect. Depletion of the export helicases UAP56 and URH49 traps mRNAs in speckles (Wang et al. 2018a), where transcripts are thought to gain export competence (Faber et al. 2022; Ilık and Aktaş 2022), and NXF1 depletion causes poly(A) RNA to accumulate inside and outside speckles (Wang et al. 2018a); PAF1C itself has been tied to export in yeast (Fischl et al. 2017) and human cells (Nagaike et al. 2011). PAF1 loss, however, raised the nuclear:cytoplasmic ratio and speckle-core poly(A) only at 48 h (Fig. 1C,D), so those links to export may reflect functions downstream of PAF1 or differences between species and cell types.

Four observations argue against a direct block to export. The change was late, whereas direct inhibition of transcription or splicing raised the ratio within 4 h (Fig. 1E) and it came mainly from the cytoplasm (Supplemental Fig. S1B). Gained intronic isoforms rose alike in both compartments and intronic isoforms became, if anything, less nuclear (Fig. 5C,D); and the smaller share of new RNA in the cytoplasm is consistent with the earlier fall in synthesis (Fig. 2G), although a moderate slowing of export is not excluded. The late redistribution may instead reflect the sustained fall in transcription or the slower growth of auxin-treated cells (Supplemental Fig. S2B). If export were limiting, it is unlikely to be for lack of *NXF1* mRNA, which was among the 18 genes whose new RNA rose at least 2-fold at 4 h (Supplemental Fig. S5B), possibly as a regulatory response.

### RNA stability and transcript buffering

RNA stabilization has been observed globally after titrating RNAPII in human cells (Olthof et al. 2025), and changes in export and stability were proposed to offset TIP60/KAT5 depletion gene by gene (Forouzanfar et al. 2025). Proposed mechanisms for this “transcript buffering” (Timmers and Tora 2018; Hartenian and Glaunsinger 2019) include imprinting of RNAPII subunits or promoter signals on nascent RNA (Goler-Baron et al. 2008; Bregman et al. 2011; Dori-Bachash et al. 2012), decay factors that shuttle between the cytoplasm and promoters (Haimovich et al. 2013; Sun et al. 2013), feedback from nuclear RNA on transcription (Berry et al. 2022), and changes in expression of the decay machinery (Slobodin et al. 2020).

Here, in measurements that need no steady-state assumption, pre-existing RNA was apparently stabilized transiently and globally, and the slowdown did not track changes in synthesis (Fig. 2F; Supplemental Fig. S4D), in line with a global buffering system as described in yeast (Garcia-Martinez et al. 2021).

Because 4sU was added alongside auxin, the RNA whose decay slowed was made before PAF1 loss, so a mark imprinted at synthesis cannot explain the slowdown, leaving a change in trans (i.e. modulation of decay machinery or a sensor of global RNA supply) as a possible explanation. Decay was not clearly slower at 0-2 h, when synthesis had already fallen to 0.62x, so the response followed the loss of synthesis. Faster decay of RNA made after PAF1 loss would appear to us as lower synthesis and cannot be resolved in this design.

### RNAPII processivity and APA

Accounts of PAF1C’s role in RNAPII processivity conflict. In human K562 cells, rapid depletion of RTF1, but not of PAF1 or CTR9, reduced synthesis toward gene 3′ ends (Žumer et al. 2021), whereas in *S. cerevisiae*, depletion of any subunit except Rtf1 lowered 3′ transcription, with a length-dependent loss within 30 minutes of Paf1 depletion (Francette and Arndt 2024). In DLD-1 cells, 3 h of PAF1 depletion produced a defect reported to be cumulative with gene length (Wang et al. 2022) that our reanalysis places in the first ∼40 kb of long genes (Supplemental Fig. S6B). Our time course helps reconcile the human accounts by separating defects in time.

In the first phase, polyadenylated output fell equally in short and long genes (Fig. 3C) and upstream APA appeared early (Fig. 4E). These premature sites lie close to the TSS (Fig. 4F), as expected from the early window of premature termination after Paf1 loss (Hou et al. 2019), and are cleaved and polyadenylated; because such products are degraded by the nuclear exosome (Chiu et al. 2018; Upadhyai et al. 2026), they are a lower bound on premature termination. The early loss of full-length output may reflect slower elongation of RNAPII already engaged on genes (Fig. 3B) or loss of the association of PAF1C with CPSF and CstF (Rozenblatt-Rosen et al. 2009; Nagaike et al. 2011; Hou et al. 2019), whereas early upstream APA may result directly from slower elongation, possibly through loss of the RTF1 latch that stimulates RNAPII speed (Fig. 3B; Vos et al. 2020). Slower RNAPII favors upstream sites in flies and yeast (Pinto et al. 2011; Geisberg et al. 2020) plausibly by widening the window for their use and letting termination factors catch RNAPII sooner (Hazelbaker et al. 2013; Fong et al. 2015).

The second phase involved a delayed loss of processivity (Fig. 3E) and late downstream shifts (Fig. 4E). Measurements within 4 h of depletion, such as those of Žumer et al. (2021) in K562 cells with a dTAG degron, fall within the window where we, too, see no length dependence, although PAF1 may be depleted at different rates in different degron systems and cell lines (here, by 1.5 h; Fig. 1A). The delayed effects could reflect cumulative chromatin dysregulation, altered availability of cleavage and polyadenylation factors, or reduced activity of CDK12/13, which PAF1C stimulates (Lopez Martinez et al. 2025) and whose loss preferentially lowers full-length output of long genes (Krajewska et al. 2019; Dubbury et al. 2018; Fan et al. 2020). Isoform-specific decay may also contribute to the late APA signal. Direct effects of PAF1C-dependent histone marks are less likely, because in yeast processivity was lost before bulk H3K36me3, H3K79me2/3, and H3K4me3 fell (Francette and Arndt 2024), unless mammals differ or the marks redistribute first. The mRNAs of most examined 3′-processing factors and PAF1C subunits changed by 8 h, but no more often than those of matched random genes (Supplemental Fig. S7D).

Together, these results separate an immediate role of PAF1C in the output of polyadenylated RNA, buffered in part by an apparent transient stabilization of existing RNA, from slower, cumulative effects on RNAPII processivity and 3′-end choice, whereas the late nuclear shift of poly(A) RNA is more simply explained by downstream effects than by a block to export (Fig. 6).

## Methods

### Cell lines and treatments

DLD-1 cells carrying a mini auxin-inducible degron (mAID; Natsume et al. 2016) on endogenous PAF1 and expressing OsTIR1 (PAF1-AID, clone 6A; Aoi et al. 2022), and the parental DLD-1 line (wild type, WT; without OsTIR1), were cultured at 37°C and 10% CO2 in high-glucose DMEM with L-glutamine (GenClone, Cat# 25-500) supplemented with 10% fetal bovine serum (Sigma-Aldrich, Cat# F2442), 1X penicillin-streptomycin (Genesee Scientific, Cat# 25-512), 1X MEM non-essential amino acids (Corning, Cat# 25-025-CI) and 1X GlutaMAX (Gibco, Cat# 35050061). For depletion or inhibition, the medium was replaced with pre-warmed medium containing 500 µM indole-3-acetic acid (auxin; Sigma-Aldrich, Cat# I3750; 1:1000 from 0.5 M in ethanol), DRB (Sigma-Aldrich, Cat# D1916) at 100 µM or pladienolide B (Cayman Chemical, Cat# 16538) at 25 nM (the full dose), or at one tenth of these doses alone or combined, each added 1:200 from stocks in dimethyl sulfoxide, or the same volume of solvent (vehicle). PAF1 depletion was confirmed by immunoblotting (Supplemental Methods).

### Poly(A) FISH and SRRM2 immunofluorescence

PAF1-AID cells were treated with vehicle or auxin, and WT cells with vehicle or the indicated drug, for 4 h or 48 h. Cells were fixed in 5% formaldehyde at room temperature for 10 min, hybridized with 1 nmol Stellaris Pos Control PolyA probe (Biosearch Technologies, Cat# T30-ATT0647N-1) overnight in the dark at 37°C, stained for SRRM2 with mouse anti-SC35 antibody (MilliporeSigma, Cat# S4045) at a 1:1000 dilution; applied Alexa Fluor 488 anti-mouse secondary antibody (ThermoFisher, Cat# A11029) at a 1:1500 dilution and a 0.01 mg/ml Hoechst 34580 solution (Sigma-Aldrich, Cat# 63493) diluted at 1:2000 and both incubated in the dark at 37°C for 30 min, and imaged on the Nikon Eclipse Ti2 microscope at the 60X objective (pixel 0.1083 µm, z-step 0.2 µm). Each condition was assessed using four replicate wells. Each experiment was stained and imaged on its own day, and each treatment was compared only with the vehicle of the same experiment and time point.

### Progressive 4sU labeling time course

Cells were seeded at 2.5 x 10⁵ cells per well of 6-well plates (3 mL; all 42 wells from one suspension) 19 h before treatment. At t = 0, the medium of each treated well was replaced with fresh medium containing 100 µM 4-thiouridine (4sU; Sigma-Aldrich, Cat# T4509; 1:500 from a 50 mM stock in water) and auxin or vehicle (Fig. 2A). Three wells per arm (auxin or vehicle) were harvested at 2, 4, 8, 12, 24 and 48 h; the three wells of an arm and time point are parallel cultures of one experiment, seeded from one suspension and treated side by side. Wells harvested at 48 h received a full medium change with fresh 4sU and auxin or vehicle at 24 h. Four wells of an untreated plate, harvested immediately before treatment without a medium change, are the unlabeled t = 0 reference (40 libraries in all).

Each well was lysed in place in 750 µL TRIzol for 5 min at room temperature, with *Kluyveromyces lactis* total RNA added to the TRIzol at 8 µg per 10⁷ cells expected in the vehicle arm at that harvest (120, 150, 200 and 450 ng at 0-4, 8-12, 24 and 48 h), the same amount for both arms. Scaling factors for each library were scaled by the mass of spike-in added to that well (see Spike-in scaling). Cell numbers, used only for per-cell values, came from a separate growth experiment with the same seeding, medium handling, 4sU and auxin dose. Trypsinized cells were counted manually in six wells before treatment and in three wells per arm at 24 and 48 h (Supplemental Fig. S2B).

### Nuclear and cytoplasmic fractionation

PAF1-AID cells were seeded at 8 × 10⁶ cells per 10 cm dish 15–16 h before treatment, with one additional dish counted on the day of harvest. At t = 0, the medium was replaced with 10 mL of medium containing auxin or vehicle. At 4 h, dishes to be labeled received fresh medium containing auxin or vehicle and 100 µM 4sU (as in the time course), and dishes were harvested at 4, 5 or 6 h (0, 1 or 2 h of label). Each replicate was done on its own day, with its auxin and vehicle dishes seeded together and harvested in parallel, and samples were protected from light throughout. Cytoplasmic and nuclear fractions were separated by NP-40 lysis and centrifugation through a sucrose cushion, and nuclei were washed and lysed in TRIzol LS (Supplemental Methods). *Saccharomyces cerevisiae* RNA was added at plasma-membrane lysis and *K. lactis* RNA at nuclear lysis, but the spike-ins were inconsistent between replicates and were not used. Replicate 1 was excluded because its nuclear enrichment of MALAT1 was well below that of replicates 2 and 3, leaving the 12 dishes of replicates 2 and 3 (two per arm and harvest; 24 libraries; Supplemental Fig. S8; Supplemental Table S2).

### RNA preparation and 3′-end sequencing

Time-course RNA was purified by chloroform phase separation of the TRIzol lysate (150 µL per 750 µL; 15,000 x g, 15 min). The aqueous phase was mixed with one volume of ethanol and bound to an RNeasy Mini column (Qiagen, Cat# 74204) with on-column DNase I digestion (Qiagen, Cat# 79256), and eluted in 30 µL of water. Fractionation RNA was purified as described in the Supplemental Methods. Newly-made 4sU RNA within total RNA pools (1.5 µg for the time course, 2 µg for fractionation) was alkylated with 10 mM iodoacetamide (Abcam Cat# ab146212) at 50°C for 15 min (Supplemental Methods), which makes reverse transcription read it as C (Herzog et al. 2017). Libraries were prepared and sequenced by Plasmidsaurus (3′-end DGE RNA-seq) where RNA was reverse-transcribed with oligo(dT)VN primers carrying unique molecular identifiers (UMI). After second-strand synthesis, cDNA was tagmented, amplified with unique dual indices and sequenced on an Illumina NovaSeq X Plus (single-end 94 nt reads).

### Image analysis

Pixel intensities were measured on maximum-intensity projections after subtracting the camera’s fixed offset (100 counts). Nuclei were segmented from the Hoechst channel and filtered as described in the Supplemental Methods, leaving 26,660 nuclei. The nuclear:cytoplasmic concentration ratio is mean poly(A) in the nucleus divided by mean poly(A) in a ring 2-12 pixels (0.22-1.30 µm) outside it. Speckle-core poly(A) was measured in the SRRM2-high core, the brightest 10% of SRRM2 pixels of each nucleus, relative to the rest of the nucleus. The rim index compares the outer with the inner fifth of the nuclear radius, and the SRRM2 coefficient of variation (SD over mean of nuclear SRRM2) measures how unevenly SRRM2 is spread.

### Read processing, poly(A) sites and spike-in scaling

#### Quality control

Libraries were screened for contaminants using Kraken2/Bracken (Lu et al. 2017; Wood et al. 2019) and no mycoplasma was found in the sequencing reads (Mollicutes ≤ 0.024% of classified reads in every library). Reads were then trimmed, aligned to a combined human (GRCh38, GENCODE v49) and K. lactis genome, UMI-deduplicated and scored for T>C conversions as described in the Supplemental Methods. Per-library read counts at each processing step for both sequencing experiments, the contamination screen, and T>C conversion rates are in Supplemental Table S2.

#### Spike-in scaling

The *K. lactis* annotation lacks 3′ UTRs, so spike-in reads were counted on 3′-end peaks called on the pooled K. lactis alignments of all 40 libraries as in Sierra (Patrick et al. 2020; 2,584 peaks), and size factors were computed by the median-of-ratios method (Anders and Huber 2010) over the 2,514 peaks detected in every library. RNA per library is ((reads x ng spike-in added) / size factor). Cell number per library was modeled for each arm from the growth experiment, using the mean count at 24 and 48 h relative to the mean count before treatment, with exponential growth at a constant rate between 0, 24 and 48 h (Supplemental Fig. S2B), including where cell number fell (auxin, 24-48 h). RNA per cell is RNA per library divided by the modeled number of cells (cells per well in Supplemental Fig. S2B).

#### Poly(A) sites

Cleavage and polyadenylation sites were called from read ends, filtered for internal priming (reads followed by a genomic A-run were kept only near a PolyA_DB 3 or PolyASite 2.0 site or downstream of an AAUAAA/AUUAAA hexamer), clustered into site groups and classified by location in each gene’s protein-coding transcripts; a gene’s main 3′ end is its main-last-exon site group with the most reads, and gene-level analyses counted only full-length reads (Supplemental Methods).

### Fraction of new RNA

Fraction new per gene and library (per site group for the 3′-end analyses) was estimated with a binomial mixture model that fits background conversions in the unlabeled libraries and allows two conversion rates for new RNA; the model is described in the Supplemental Methods.

### Decay

Old RNA per gene and library O = (1 − f) × RNA per library, with f the fraction new. Its cumulative loss since t = 0 (K(t)) is

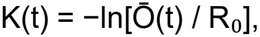

with Ō(t) the mean old over the three libraries of an arm and harvest and R₀ the mean over the t = 0 libraries (genes with ≥ 25 reads in each). The decay rate constant over an interval between consecutive harvests is

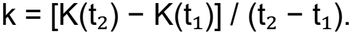

Decay was measured per library rather than per cell because cell division dilutes RNA per cell but destroys none, so slower growth in auxin cannot appear as slower decay. The decay ratio of an interval, auxin/vehicle (Fig. 2F), is

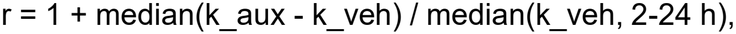

over the genes whose old RNA is measurable in both arms (a mean of ≥ 10 old reads per library at both ends of the interval): 6,455, 6,414, 5,006 and 3,989 genes over 0-2, 2-4, 4-8 and 8-12 h. The denominator is each gene’s overall vehicle rate: the least-squares slope of K over the 2-24 h harvests, weighted by each harvest’s old reads (harvests with a mean of ≥ 10 old reads, at least two per gene). Its ranking of genes was compared with published rates (RNADecayCafe, Vock et al. 2026; Supplemental Fig. S4A). After 12 h little old RNA remains in most genes, so per-interval values are drawn only to 12 h. The same estimator within classes of published mRNA stability gives Supplemental Fig. S4C.

### Synthesis estimates

Synthesis in an interval is the new RNA gained plus the new RNA that decayed during it (a mass balance), per modelled cell (Fig. 2G):

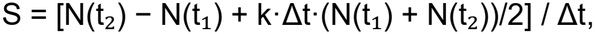

with N the mean new RNA per library (f x RNA per library; N(0) = 0), Δt = t₂ - t₁, and k the gene’s vehicle rate, multiplied in auxin by the interval’s decay ratio so that slower decay is not counted as synthesis. Per gene, auxin/vehicle of S was converted to per cell with the modeled cell numbers at the interval midpoint and summarized as the median over a fixed panel of 6,476 genes measurable at every harvest to 24 h. The sensitivity of these estimates to the decay input, and validation of the decay and synthesis estimates with planted changes, held-out libraries and simulated libraries, are described in the Supplemental Methods (recovery of planted decay changes, Supplemental Table S3).

### Differential expression

Gene counts of the three auxin and three vehicle libraries per time point were compared with DESeq2 v1.46.0 (Love et al. 2014; Wald test) using per-cell size factors ((spike-in size factor / ng spike-in) x modelled cell number), so that a change shared by all genes is kept rather than normalized away. Total-RNA counts were fitted once over the 36 labeled libraries and tested per time point; new-RNA counts (fraction new x reads, rounded) were fitted per time point. Genes needed ≥ 10 reads in ≥ 3 libraries (9,857 genes tested in total RNA and 9,478 in new RNA) and were called at Benjamini–Hochberg q < 0.05 within each time point, without a fold-change threshold (Fig. 2E). False calls were estimated from arm-mixed library splits (Supplemental Methods). Genes called in total RNA were grouped by the direction and time of their first call (early, 2-4 h; mid, 8-12 h; late, 24-48 h; Supplemental Fig. S5A). The earliest responders are the genes whose new RNA per cell was called significantly higher at 4 h by at least twofold (Supplemental Fig. S5B; Supplemental Table S1).

### Gene length and RNAPII elongation

#### Elongation speed

RNAPII elongation rates (Fig. 3B) were estimated from published flavopiridol run-off PRO-seq of DLD-1 cells with PAF1 present or depleted for 3 h by a dTAG degron (Wang et al. 2022; one library per condition), as described in the Supplemental Methods. The model curves of Fig. 3A, the 2 h length comparison of Fig. 3C and the published profiles of Supplemental Fig. S6 are also described there.

#### New RNA by gene length

Effective length is the genomic distance from the gene’s TSS to its main 3′ end, taking the TSS as the start of its MANE Select transcript (Morales et al. 2022). Because 4sU and auxin were added together, a library’s new RNA is the RNA made since auxin addition and still present at harvest. Per gene and harvest it was compared between arms directly, with no decay model: the mean over three libraries of new reads divided by the per-cell size factor, as log2 auxin/vehicle, for genes with ≥ 10 reads per library (vehicle mean). The length slope per harvest (Fig. 3E) is the coefficient of a median regression on log10 effective length (robust to outlier genes), with or without the stated covariates. Each harvest’s slope was read from its own interval, and the change between the last two harvests was tested directly. New RNA accumulates, so a late harvest still contains RNA made in the first hours, and a late slope understates the length dependence of the RNA made late.

#### Poly(A) signal of 3′ ends in the main last exon

The hexamer analysis of Fig. 3D is described in the Supplemental Methods.

### Alternative polyadenylation analysis

APA was called in new RNA. At each harvest, site-group counts of new RNA (fraction new x reads, rounded) in the three auxin and three vehicle libraries were compared using DEXSeq v1.56.0 (Anders et al. 2012). DEXSeq gives one P value per site group; these were combined into one P value per gene with the Simes method (Simes 1986), which credits several sites changing together, and genes were called at Benjamini-Hochberg q < 0.05 within each harvest. Total RNA was tested the same way. Supplemental Fig. S7A gives its share of reads at the gained site where it has ≥ 10 reads per library (vehicle mean). In each call, the site group gaining most usage in auxin and the one losing most define the event. Its type is the location of the gained site, or of the lost site when the gain is in the main last exon: intragenic (intron or internal exon), tandem 3′ UTR (both in the main last exon), alternative last exon, or read-through (past the last protein-coding 3′ end; Fig. 4A). Its direction is whether the gained site lies upstream or downstream of the lost one. For Fig. 4D, at each later harvest without a call, the gene leans the called way if its shift in 3′-end position (the read-weighted mean rank of its site groups, auxin - vehicle), oriented by the first call, is above 0. The position of a gained site (Fig. 4F) is its genomic distance from the TSS (the MANE Select start, as above) as a percentage of the distance to the main 3′ end.

The reference distribution in Fig. 4F and the comparison of 3′-processing factors with expression-matched random gene sets (Supplemental Fig. S7D) are described in the Supplemental Methods.

### Fractionation analysis

Fraction new was estimated per fractionation library as with the time-course data, and purity was taken as the nuclear/cytoplasmic ratio of *MALAT1* and *NEAT1* reads per million in each dish (Supplemental Fig. S8B). Since the spike-ins for these samples were not consistent between biological replicates, every statistic is a within-harvest ratio. The nuclear bias of an isoform (Fig. 5B and C) compares two 3′ ends (reference vs alternate) of one gene from one harvest,

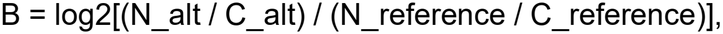

with N and C the new-RNA reads in the nuclear and cytoplasmic library of a 2 h-labeled dish, so that fraction yield and gene expression cancel. The reference was the gene’s main 3′ end unless otherwise stated. Both sites had to be supported sites (Supplemental Methods) and each pair needed ≥ 10 reads (vehicle mean) at every label time. Per dish, the gene pairs’ 2 x 2 tables (site x compartment) were pooled into one Mantel-Haenszel common odds ratio, which weights each gene by its depth and needs no pseudocount. The log2 values of the two dishes per arm were averaged, and 95% intervals combine 2,000 gene-pair resamples with the spread between dishes beyond gene sampling. Fig. 5D,E and Supplemental Fig. S8A,C are described in the Supplemental Methods.

### Statistics and AI usage

The unit of replication is the dish or well for sample harvest. Time-course replicates are parallel wells of one experiment; fractionation replicates were done on different days, each with its auxin and vehicle dishes seeded together and harvested in parallel. A gene or site group is at the read floor when it averages ≥ 10 reads per library over the harvest’s vehicle libraries (or over the arm or read type named). Estimates that pool all libraries of a harvest have 95% intervals of ±1.96 delete-one-library jackknife standard errors. Summaries over genes use gene bootstraps (2,000 resamples; 500 for Fig. 3B and Supplemental Fig. S3E), adding the spread between dishes or library splits where stated. Arm-mixed splits, the nine divisions of a harvest’s six libraries into two groups that each hold two libraries of one arm and one of the other, estimate false calls due to technical variation. Permutation tests (Fig. 3D) used 10,000 permutations. Imaging replicates were summarized by the median over nuclei and compared with the same-day vehicle by Welch’s t-test on log2 medians. P values were adjusted by Benjamini-Hochberg over genes within each time point for sequencing calls, over the 3 classes x 4 harvests of Fig. 3D, and over the 46 imaging contrasts of Fig. 1 and Supplemental Fig. S1. Software and versions (R v4.5.3; R v4.4.1 for the differential-expression stages and R v4.4.3 for the response groups of Supplemental Fig. S5B and Table S1; R Core Team 2026) are listed in Supplemental Table S4. Claude Opus 5.5 was used in editing of this manuscript and to assist in writing code used in the analyses presented in this text.

## Software availability

Analysis code, processed data, configuration files and the exact package versions are available at doi: [TBD].

## Data access

Sequencing data from this study have been submitted to the NCBI Gene Expression Omnibus under accession number [**TBD**]. Raw immunoblot scans, maximum-intensity projections and segmentations of all images, and the raw image files (.nd2) of the images shown in Fig. 1 and Supplemental Fig. S1 are available at doi: [**TBD**]. The following published datasets were reanalyzed here: PRO-seq and TT-seq of DLD-1 PAF1-FKBP12^F36V^ cells (GEO GSE192848: GSM5825746-GSM5825751, GSM5825753, GSM5825754, GSM5766812, GSM5766813; Wang et al. 2022); PAF1 ChIP-seq of DLD-1 PAF1-AID cells (GSE202184: GSM6102794–GSM6102797; Aoi et al. 2022); mRNA decay rates of 13 human cell lines (RNADecayCafe; Vock et al. 2026); and the poly(A) site atlases PolyA_DB 3 (Wang et al. 2018b) and PolyASite 2.0 for GRCh38 and Ensembl 96 (Herrmann et al. 2020).

## Acknowledgments

We are grateful to the lab of Dr. Ali Shilatifard for generously providing the PAF1-AID DLD-1 line used in this study and Dr. Vijay Ramani for assisting with the process. We additionally thank Aakash Grover and Drs. Karen Arndt and Sarah Hainer for providing comments during the writing of this manuscript. We are appreciative of the labs of Drs. Chun-Kan Chen, Amber Stratman, Silvia Jensen, and David Kast for sharing instruments and other equipment used in this work. This work was supported by the RISE Faculty Fellowship from the Department of Cell Biology and Physiology, Washington University School of Medicine, and by the Principles in Cardiovascular Research Training Grant (T32 HL007081) from the National Heart, Lung, and Blood Institute. We acknowledge the Research Infrastructure Services (RIS) group at Washington University in St. Louis for providing computational resources (Compute2) and services needed to generate the research results delivered within this paper (https://ris.wustl.edu). A.M.F. designed research; A.M.F. and M.K. performed research; A.M.F. and M.K. analyzed dta; A.M.F. contributed new analytical tools; and A.M.F. wrote the paper.

