## Supplemental Methods and Figures for "Progressive changes in RNA dynamics after acute PAF1 loss"

##### Immunoblotting

Cells were lysed in RIPA buffer (Cell Signaling Technology, Cat# 9806S) with 1X cOmplete EDTA-free protease inhibitor cocktail (Roche, Cat# 11873580001) following the manufacturer's instructions. Protein concentrations were measured with the Pierce BCA protein assay kit (Thermo Scientific, Cat# 23227) to load equal amounts onto 8% polyacrylamide gels for SDS-PAGE. Proteins were transferred onto nitrocellulose membranes (Thermo Scientific, Cat# 88018; 0.45 micron pore size), blocked for 1 h with 5% non-fat dry milk in TBST, and incubated overnight at 4°C with α-PAF1 (Cell Signaling Technology, Cat# 12883, RRID: AB_2798052) and α-GAPDH (Cell Signaling Technology, Cat# 5174, RRID: AB_10622025) antibodies. Membranes were washed, incubated with an anti-rabbit secondary antibody (Cytiva, Cat# NA934V), and developed with SuperSignal West Pico PLUS Chemiluminescent Substrate (Thermo Scientific, Cat# 34580) and SuperSignal West Femto Maximum Sensitivity Substrate (Thermo Scientific, Cat# 34096).

#### Nuclear and cytoplasmic fractionation

Cells were rinsed with cold PBS, detached with 3 mL TrypLE Express (5 min, 37°C), diluted with 5 mL cold PBS, pelleted (400 × g, 7 min), washed in 1 mL cold PBS (300 × g, 5 min) and lysed for 5 min on ice in 200 µL cytoplasmic lysis buffer (0.15% NP-40, 150 mM NaCl, 50 U/mL SUPERase•In [Invitrogen, Cat# AM2696] and 1X cOmplete EDTA-free protease inhibitor [Roche, Cat# 11873580001]). Lysates were layered onto 500 µL sucrose buffer (10 mM Tris-HCl pH 7.0, 150 mM NaCl, 25% (w/v) sucrose [Sigma-Aldrich, Cat# S0389], 40 U/mL SUPERase•In and 1X protease inhibitor) and centrifuged at 16,000 × g for 10 min at 4°C; the supernatant was taken as the cytoplasmic fraction. Nuclei were washed in 800 µL nuclear wash buffer (PBS with 0.1% Triton X-100, 1 mM EDTA, 50 U/mL SUPERase•In and 1X protease inhibitor; 1,150 × g, 1 min), resuspended in 40 µL PBS and lysed in 225 µL TRIzol LS.

#### Fractionation RNA purification

Nuclear TRIzol LS lysates were phase-separated with 45 µL chloroform (3 min at room temperature, then 15 min at maximum speed), and the aqueous phase was mixed with 1,050 µL Buffer RLT and 750 µL ethanol; cytoplasmic fractions were mixed directly with 2.45 mL Buffer RLT and 1.75 mL ethanol. Both were purified on RNeasy Mini columns (Qiagen, Cat# 74204) with on-column DNase I digestion (Qiagen, Cat# 79256; 15 min, room temperature) and eluted in 50 µL water.

#### SLAM conversion

Total RNA (1.5 µg for the time course, 2 µg for fractionation) in 30 µL of water was combined with 70 µL of reaction mix to give 10 mM iodoacetamide (Abcam, Cat# ab146212; from a 100 mM stock in ethanol made immediately before use and protected from light), 50 mM sodium phosphate pH 8.0 and 50% (v/v) DMSO, and incubated at 50°C for 15 min in the dark. Reactions were quenched on ice with 17 µL of 1 M DTT, and RNA was precipitated with sodium acetate (pH 5.2), GlycoBlue (Invitrogen, Cat# AM9515) and ethanol (30 min, −80°C), pelleted at maximum speed for 30 min at 4°C, washed with 75% ethanol and resuspended in water.

#### Image analysis

Nuclei were segmented from Hoechst with Cellpose v4.0.8 (cpsam model; Stringer et al. 2021; Pachitariu et al. 2025). Nuclei touching the image edge, with circularity below 0.5, outside 40-400 $µm^2$, or without clear SRRM2 speckles (Otsu separability of SRRM2 pixel intensities, below 0.6) were excluded, leaving 26,660 nuclei.

#### Read processing and poly(A) sites

*Quality control.* Reads were screened for contaminating organisms with Kraken2 v2.17.1 (Wood et al. 2019) and Bracken v3.1 (Lu et al. 2017) and processed with the fastq2EZbakR workflow (Vock et al. 2025): trimming with fastp v0.23.4 (Chen et al. 2018); end-to-end alignment with STAR v2.7.10b (Dobin et al. 2013), allowing up to 20 mismatches so that heavily labeled reads are kept, to GRCh38 (GENCODE v49; Frankish et al. 2023) combined with the K. lactis NRRL Y-1140 genome (GCF_000002515.2); UMI deduplication with UMICollapse v1.1.0 (Liu 2019); and counting of T>C mismatches per read at base quality ≥ 30, excluding SNPs called with bcftools v1.22 (Danecek et al. 2021) in the pooled unlabeled libraries of each experiment. Analyses used uniquely mapped (NH = 1) primary alignments. Library correlations (Supplemental Fig. S2A) are Pearson r of log2(counts per million + 1) over the 10,484 genes with more than 100 reads in total.

*Poly(A) sites*. Libraries were sequenced single-end in the sense orientation (94 nt), so each read extends toward the RNA's 3′ end. Reads from short inserts run into the poly(A) tail, which the provider trims to 10 A's. Reads ending in ≥ 10 A's with a unique alignment and no soft-clipped 3′ end (poly(A) site-supporting or PASS reads, about 13% per library) mark cleavage sites. The A's that remained after trimming align past the cleavage site, mismatched against the genome, and were removed before the site was called. To avoid artifacts from oligo(dT) priming inside the RNA, PASS reads followed by ≥ 6 A's in the next 10 genomic nt were not used to call sites unless they lay within 24 nt of an annotated site (PolyA_DB 3, Wang et al. 2018; PolyASite 2.0, Herrmann et al. 2020) or 10-35 nt downstream of an AAUAAA/AUUAAA hexamer; this filter applies only to site calling, not to read counting. PASS read ends were clustered (±12 nt, ≥ 10 reads) into 66,077 sites (7,553 more than 24 nt from any annotated site). Sites were assigned to genes, including up to 2 kb past annotated gene ends. Sites of one gene within 150 nt of each other, the reach of read assignment, cannot be counted separately and were chained into site groups (so a group can span more than 150 nt), each represented by its most-read site. The 39,374 groups with ≥ 20 reads over all libraries were analyzed. Every read was then assigned to the nearest site on its strand lying 20 nt upstream to 150 nt downstream of its 3′ end (about 64% of reads per library). Each group was classed by location in the gene's protein-coding transcripts as main last exon (the last exon holding the MANE Select 3′ end; Morales et al. 2022), intron, internal exon, alternative last exon, or past the last protein-coding 3′ end (up to 2 kb). A gene's main 3′ end is its main-last-exon site group with the most reads. A site group was called supported if its representative site had no downstream genomic A-run (< 6 A's in the next 10 nt) and either lay within 24 nt of a PolyA_DB 3 or PolyASite 2.0 site or had AAUAAA/AUUAAA at −35 to −10 nt (27,919 groups; 32% with atlas support only).

*Full-length reads.* Gene-level counts used full-length reads only: reads assigned to the gene's main last exon or past its last protein-coding 3′ end (up to 2 kb beyond the annotated end, or within a non-coding extension of the gene). Reads ending at intronic, internal-exon or alternative-last-exon sites were excluded, because those ends rise relative to the main end after PAF1 loss and would mix shortened products into gene output. Reads assigned to more than one gene or covering no T were excluded.

#### Fraction of new RNA

Unlabeled RNA still bears occasional T>C changes from sequencing and reverse-transcription errors. This background was fitted in the four unlabeled libraries as a mixture of three binomial components. Because the share of the high-rate component varies between genes, each gene's background weights were estimated from its own unlabeled reads as if 200 extra reads in the pooled proportions had been added, so genes with few reads stay close to the pooled background (at 200 reads, halfway) and genes with many reads follow their own data. Each labeled library's reads were then described as old reads, at the background conversion rates, plus new reads, in the standard binomial-mixture framework (Jürges et al. 2018; Vock and Simon 2023; Vock et al. 2025). A gene's fraction new is the share of its reads attributed to new RNA. New RNA in this design spans a range of label densities. 4sU incorporation rises over the first hours of labeling (Supplemental Fig. S3A; Berg et al. 2024), so a single conversion rate would count lightly labeled new RNA as old. We therefore allowed two conversion rates for new RNA, each at least five times the mean background rate, with both rates and their proportions fitted per library by maximum likelihood (Supplemental Fig. S3A,D). From 8 h, the fit puts more new reads at the second rate in every library than in any simulated one-rate library (Known-truth libraries, below; Supplemental Fig. S3C,D). With these fixed, each gene's fraction new was estimated by maximum likelihood from its own reads (for 3′-end analyses, each site group's fraction new was estimated in the same way from that site group's reads). This treats each gene's new reads as carrying its library's mix of light and heavy labeling. It is an approximation. Rapidly turned-over genes hold mostly recently made, more heavily labeled RNA, so it overstates the decay of the fastest-decaying genes. Genes whose conversion rate in the unlabeled libraries was more than three times the pooled rate (one-sided binomial $P < 10^{-6}$, ≥ 500 T positions; 39 genes) were removed before any fitting and enter no analysis. In the fractionation the same test, run per compartment, flagged 77 nuclear and 127 cytoplasmic site groups; these lose their new- and old-RNA values but keep their total reads. For the fractionation libraries, the background was fitted in the same way on the four unlabeled libraries of each compartment (replicates 2 and 3).

#### Validation of the decay and synthesis estimates

*Sensitivity of synthesis to the decay input.* The loss of synthesis held under every decay input tested: 0.61-0.62x vehicle over the first 2 h and, over 2-12 h, 0.39x with the measured decay ratios, 0.38-0.43x across nine alternative decay inputs and 0.48x if auxin decay were unchanged. The synthesis estimate depends on the decay rates it adds back, increasingly after the first interval: new RNA lost to decay is 12%, 28%, 42% and 71% of the typical vehicle gene's estimate over 0-2, 2-4, 4-8 and 8-12 h. We therefore recomputed it with only the decay input changed. The nine alternative inputs were the decay change of the synthesis panel of Fig. 2G (0.40x), the decay change from the independent check of reduced decay rate (below; 0.43x), the decay change per published-stability fifth

(0.38x), vehicle rates x 0.75 or x 1.25 in both arms (0.39x and 0.38x), each gene's rate set to its stability fifth's median (0.39x), published RNADecayCafe rates (0.39x), each gene's own interval decay in each arm (0.39x), and the tracer form (0.39x): synthesis from the rise of each gene's new-to-old RNA ratio ($S = O \times d(N/O)/dt$), which needs no decay rate because new and old RNA of a gene decay alike.

*Planted decay changes.* Each read's probability of being old was computed from its conversions, using the library's labeled rates and the pooled background, and reads were removed at random in proportion to that probability and to the extra loss that 15% or 30% faster decay would cause over 2-24 h, in one arm at a time (vehicle, then auxin; two replicates each). This showed how much of a true change the decay ratio recovers: 1.05, 0.98, 0.88 and 0.75 of the planted change over 2-4, 4-8, 8-12 and 12-24 h (response slopes; Supplemental Table S3), so where recovery is partial, reported changes are, if anything, too small.

*Independent check of reduced decay rate.* Slower decay in auxin would leave relatively more old RNA in fast-decaying genes. At each harvest to 12 h, the genes measurable at that harvest were divided into fifths by average published decay rate in RNADecayCafe (Vock et al. 2026), and the auxin/vehicle ratio of old RNA per library was taken for the median gene of each fifth (Supplemental Fig. S4B). Equal decay predicts bars of equal height and slower auxin decay a rise of the bars with decay speed (summarized as the slope of the fifths' medians on their vehicle decay rate). Only the 4 h and 8 h harvests test the slowdown: at 2 h, equal-decay simulations (simulated libraries with equal decay in both arms and each arm's measured 4sU uptake, analyzed as the real data) give a rise as large as the one measured, and after 8 h a bias of the fraction-new model (Fraction of new RNA, above) steepens the rise.

*Coupling of decay to synthesis.* To ask whether genes that lose more synthesis also slow decay more, synthesis changes were measured from one library per arm and harvest and decay changes from the other two, so that their errors are independent, in each of the three such held-out-library splits. For each pair of intervals to 12 h, the correlation across genes (the means of Pearson r over the three held-out-library splits) between a gene's synthesis change in one interval and its decay change in the same or a later interval was compared with library noise alone (Supplemental Fig. S4D). To gauge the correlation library noise alone produces, the two auxin and two vehicle decay libraries were regrouped into two halves of one auxin and one vehicle library each, in both possible pairings; the difference between halves contains no treatment effect and was correlated with the synthesis change as for the real data. Over the six interval pairs it gave r −0.02 to 0.02 and 0.00 to 0.03 for the two pairings, the same range as the real data (−0.02 to 0.03). Genes with synthesis ≤ 0 in an arm were excluded, and 0-2 h is not reported because its per-gene decay change does not reproduce between libraries.

*Known-truth libraries.* We edited real reads from two unlabeled $t = 0$ libraries so that each read became new with probability $1 - \exp[-(k + k\_dil)t]$, where $k$ is its gene's vehicle decay rate and $k\_dil$ the dilution by growth. New reads received T>C conversions at a known labeled rate: one rate (4.5% per T) or two populations (3.0% and 6.7% per T, with 40% of new reads at the higher rate); both average 4.5%, within the 2.3–6.1% per T observed for new RNA. Five label times (2-24 h) from each source library gave 10 libraries per uptake model, which we processed with the production pipeline (Supplemental Fig. S3C).

*Arm-specific 4sU uptake.* To ask whether the lower 4sU uptake of auxin libraries (Supplemental Fig. S3A,D) could alone produce the measured changes in decay and synthesis, we built known-truth libraries for three arms. The arms shared every read and the same new reads, so true synthesis and decay were equal; they differed only in uptake. Uptake followed the two-population model. At each label time, we set an arm's mean labeled rate so that a one-rate fit of its simulated library matched the one-rate fit of the real libraries of that arm. The vehicle-like arm and the first auxin-like arm put 40% of new reads at the higher rate; the second auxin-like arm used a 25% high-rate share, close to that of the real auxin libraries (about 27%). The same random seed was used for all libraries, so conversions differed between arms only through simulated uptake. Ten libraries per arm were processed (5 label times x 2 source libraries) with the production pipeline. Auxin/vehicle decay and synthesis ratios were computed per interval as for Fig. 2F,G, with the unedited source libraries as $t = 0$, and 95%

intervals came from 500 gene-bootstrap replicates (Supplemental Fig. S3E). Both auxin-like arms gave auxin/vehicle decay and synthesis ratios within 2% of 1 over 0-12 h (decay 0.98-1.02, synthesis 0.99-1.01).

#### Differential expression

*Per-gene changes (Fig. 2D*). For each gene and time point, RNA per cell was the gene's DESeq2-normalized count (reads divided by the library's per-cell size factor), averaged over each arm's three libraries. The per-gene change is log2 of the auxin mean over the vehicle mean: a ratio of arm means. Genes are those tested in Fig. 2E (≥10 reads in ≥3 libraries: 9,857 for total RNA, 9,478 for new RNA). A gene with no reads in one arm at a time point was kept at ±6 (log2) as an extreme change. A gene with no reads in either arm was left out. The panel shows the median gene and the interquartile range.

*Models.* Total-RNA counts of the 36 labeled libraries were fitted with design ~ arm x time point, and each time point was tested by a Wald contrast of auxin with vehicle; new-RNA counts (fraction new x reads, rounded) were fitted separately for each time point (design ~ arm), because their between-library noise falls about fivefold from 2 to 24 h; a single shared fit estimates one dispersion per gene, so the quieter late libraries set its noise level and made the early tests too permissive. The per-cell size factors (Methods) were supplied directly. Genes were tested if they had ≥ 10 reads (full-length reads for total RNA; rounded new reads for new RNA) in ≥ 3 of the 36 labeled libraries. Independent filtering and

Cook's-distance outlier removal were turned off; otherwise DESeq2 (v1.46.0) defaults were kept, with Benjamini-Hochberg q values within each time point. Reported log2 fold changes are unshrunken Wald estimates.

*False-call estimation.* False calls were estimated by repeating each test on the nine splits of the six libraries into groups that each mix two libraries of one arm with one of the other. The false-call rate at a time point is the mean number of calls over the nine splits at the real test's P-value cut-off, divided by the number of real calls: 5.1% at 2 h and 0.1–1.1% at 4–48 h in new RNA, and 0% at 2 h and 0.1–8.5% at 4–48 h in total RNA. Mixed splits keep part of the real effect, so these rates overestimate false calls.

*Response groups (Supplemental Fig. S5B; Supplemental Table S1).* Each gene of Supplemental Fig. S5B and Supplemental Table S1 was assigned the first group that applies: RNA machinery (Gene Ontology sets for RNA polymerase complexes, transcription initiation and elongation, mRNA processing, nuclear mRNA catabolism and decapping, and RNA export and mRNA transport, plus the mRNA-processing factors RSRP1 and CLK3, which these sets do not annotate); immediate-early / stress (Hallmark sets TNF-α signaling via NF-κB, p53 pathway, UV response up, apoptosis, hypoxia and unfolded protein response); or other. Gene sets are from MSigDB v7.5.1 (Liberzon et al. 2015); set names and the references for RSRP1 and CLK3 are in Supplemental Table S1.

#### Gene length and RNAPII elongation

*Expected outcomes (Fig. 3A).* The curves of Fig. 3A come from an RNAPII transit model with illustrative, not fitted, parameters. RNAPII initiates continuously and travels at 2.25 kb/min. As PAF1 is lost (modeled as an exponential decline to 10% by 2 h, consistent with Fig. 1A), either initiation falls to 0.6 of vehicle, each kb carries an added premature-termination hazard of 1/150, or only 65% (strong poly(A) signal) or 45% (weak signal) of completed transcripts yield a polyadenylated 3′ end.

*Elongation speed.* RNAPII speed was measured from published flavopiridol run-off PRO-seq of DLD-1 cells with PAF1 present (DMSO) or depleted by a dTAG degron (a different degron system from the AID line used here) for 3 h, with flavopiridol added for the last 60 min (Wang et al. 2022; one library per condition). Flavopiridol stops new pause release, so RNAPII already in gene bodies runs off and leaves a cleared zone. Active genes were called from DLD-1 DMSO TT-seq (GSE192848): sense density over the gene body at least 4-fold the 75th percentile of upstream-flank density, with at least half the body free of other protein-coding genes. For 608 active genes ≥ 200 kb, we found the distance at which the run-off ratio (PRO-seq with / without flavopiridol, summed over genes in each distance window) had recovered half-way from its trough to its plateau (the clearance edge); this distance was divided by 60 min to give the elongation rate (Fig. 3B). The 95% intervals come from gene bootstraps and so cover gene sampling only.

*Length comparison at 2 h (Fig. 3C).* RNAPII that started at auxin addition can have travelled at most 270 kb by the 2 h harvest (2.25 kb/min, the speed with PAF1 present, x 120 min), so every full-length new transcript of a longer gene comes from RNAPII already on it. Genes longer than 270 kb were compared with genes shorter than 4.53 kb, the shortest tenth of effective length, as a difference of medians with a 95% delete-one-library jackknife interval.

*Published PAF1 and RNAPII profiles (Supplemental Fig. S6).* For Supplemental Fig. S6A, we used spike-in-normalized PAF1 ChIP-seq of DLD-1 PAF1-AID cells after 2 h of auxin or vehicle (two replicates; Aoi et al. 2022). We subtracted each track's background (median signal 3-10 kb upstream of TSSs) and divided each gene's signal in distance windows by its own mean 10-15 kb past the TSS. Active genes (used for elongation rate calculations) were grouped by canonical transcript length (20–50, 50–100, 100–200, 200–400, ≥ 400 kb), and in each class the quarter with the highest TT-seq density was kept (1,619 genes); the 1,405 with positive PAF1 signal 10–15 kb past the TSS in every track were profiled.

Supplemental Fig. S6B gives log2 dTAG/DMSO of PRO-seq (two replicate pairs) and TT-seq (one pair) of PAF1-depleted DLD-1 cells (Wang et al. 2022) in windows of distance from the TSS, over the 424 genes with an effective length ≥ 200 kb, each gene's windows stopping 15 kb before its main 3′ end. We recomputed the processivity score of that study (log2 PRO-seq in the last 15% over the first 15% of each gene) on the same genes. It fell by 0.81 log2 after dTAG; a uniform loss along the gene would need a slope of −0.33 log2 per 100 kb to produce this fall. Instead, the PRO-seq change was 90% complete by 36 kb (95% interval 33-38 kb) and nearly flat beyond 80 kb (+0.04 log2 per 100 kb, 95% interval +0.01 to +0.05), so the score's fall reflects a change near the promoter.

The two sets of genes ≥ 200 kb answer different questions (409 genes are in both): Fig. 3B uses all genes active in DLD-1 TT-seq whose canonical transcript is ≥ 200 kb (608), so the run-on front stays inside every gene; Supplemental Fig. S6B uses this study's tested genes with an effective length ≥ 200 kb (459), keeping those whose ends lift cleanly to hg19 (452), with no other same-strand protein-coding gene inside them (434), and with ≥ 10 DMSO PRO-seq reads per library (424).

The run-on fronts drawn in Fig. 3C and Supplemental Fig. S6 are the elongation speeds of Fig. 3B multiplied by the time since the degron was induced (auxin addition in this study, 2 h in Aoi et al. 2022 and 3 h of dTAG in Wang et al. 2022), taking PAF1 as lost at once, so each front is the farthest RNAPII that started at induction can have traveled. Published data were analyzed using the processed tracks deposited in GEO. Aoi et al. 2022 ChIP-seq tracks (GSE202184; spike-in normalized by the authors) are on GRCh38. Wang et al. 2022 PRO-seq and TT-seq tracks (GSE192848) are on hg19; gene TSSs and 3′ ends were lifted from GRCh38 to hg19 with the UCSC hg38ToHg19 chain, and genes whose ends did not lift to one chromosome and strand, or whose span changed by more than 2%, were dropped.

#### Poly(A) signal and APA analyses

*Poly(A) signal of 3′ ends in the main last exon.* To ask whether 3′ ends with a weak poly(A) signal depend more on PAF1C, we compared 3′ ends of the same gene, which share its transcription and length. We used genes with at least two site groups in the main last exon (its main 3′ end and any tandem 3′ UTR ends), each with ≥ 10 reads per library (vehicle mean), and excluded site groups followed by ≥ 6 genomic A's in the next 10 nt, whose reads may come from oligo(dT) priming inside the RNA. Each site group was classed by the hexamer 10-35 nt upstream of its representative site (Beaudoing et al. 2000) as AAUAAA, AUUAAA, another single-nucleotide variant of AAUAAA (not AAAAAA), or none. Its change is the log2 auxin/vehicle ratio of its share of the gene's new-RNA reads, pooled over an arm's three libraries (with pseudocounts of 0.5 on the site group and 1 on the gene total). A linear model on these changes, after subtracting each gene's mean so that only differences between ends of the same gene count, compared each hexamer class with ends without a hexamer, adjusting for other features of the site: UGUA presence 30-100 nt upstream (the CFIm binding motif), a downstream-element score (z-scored U fraction plus z-scored GU/UG dinucleotide count, 5-40 nt downstream), distance from the TSS, site and gene read depth, the logit of its share of the gene's new reads in vehicle, and whether it is the gene's most 3′ last-exon site group. For P values, we shuffled the signal features of each site group (hexamer class, UGUA presence and downstream-element score, kept together) among the last-exon site groups of its gene, leaving the other covariates in place, and refit the model, 10,000 times. The two-sided P value is the share of shuffles whose coefficient lay at least as far from the shuffled mean as the observed one, counting the observed data as one shuffle: $(1 + n)/(1 + 10,000)$, where n is the number of such shuffles. P values were Benjamini-Hochberg-adjusted over the three hexamer classes and four harvests.

*Site-usage tests.* At each harvest, DEXSeq v1.56.0 (Anders et al. 2012) tested the new-RNA counts of site groups with ≥ 10 reads summed over the six libraries, in genes with ≥ 2 such groups (site groups as DEXSeq exons; design ~ sample + exon + condition:exon, independent filtering off); each gene's P value was the Simes combination of its site-group P values, and genes were called at Benjamini–Hochberg $q < 0.05$ within each harvest.

*Gained and lost isoforms (Supplemental Fig. S7B,C).* We classed each new-RNA APA call by new RNA per cell (log2 auxin/vehicle) at its gained and lost site groups: gained (gained site up per cell), kept (down, but less than the typical gene at that harvest) or loss-driven (down as much or more). The typical gene at a harvest is the median, over the genes tested for new-RNA APA at the read floor, of log2 auxin/vehicle new RNA per cell with each gene's site groups summed; the dashed black line in each panel of Supplemental Fig. S7B is the median of these harvest values over the panel's calls. Only calls whose two site groups together reach the read floor are classed (2,457 of 2,502 calls). Across calls, the per-cell changes at the gained and lost sites correlated positively (Spearman $\rho$ +0.47 to +0.52 in each direction, for early (2-8 h) and late (12-48 h) calls), partly because both share the gene-wide fall in synthesis. Supplemental Fig. S7C compares, auxin − vehicle, the share of new reads ending upstream of, at or past each gene's main 3′ end, summed over genes grouped by their first call (upstream, downstream or never called).

*Reference distribution of Fig. 4F and 3′-processing factors.* The reference distribution in Fig. 4F (gray) is the same measure (position as a percentage of the distance from the TSS to the main 3′ end) for every expressed site group outside the main last exon (intron, internal exon, alternative last exon and read-through; a vehicle mean of ≥ 10 reads per library at every harvest; 1,647 site groups in 1,066 genes). For Supplemental Fig. S7D, we listed in advance 32 3′-processing factors and PAF1C subunits; 28 were in the expression tables (CSTF3, PABPN1, SCAF8 and WDR61 were not): 23 3′-processing factors (CPSF, CstF, CFIm and CFIIm subunits, poly(A) polymerase, U1 snRNP, suppressors of intronic polyadenylation and XRN2) and 5 PAF1C subunits. The number of 3′-processing factors and PAF1C subunits whose mRNA was called changed by 8 h (Supplemental Fig. S7D) was compared with 10,000 expression-matched random gene sets drawn within expression deciles (deciles of mean expression, DESeq2 baseMean of the total-RNA fit, among the 9,857 tested genes). A factor was counted as changed when called at $q < 0.05$ in total or new RNA, per-cell scale, at any harvest up to 8 h.

#### Fractionation analyses

*Isoform shifts by compartment (Fig. 5D; Supplemental Fig. S8C).* We took the genes whose earliest total-RNA APA call in the time course (4 or 8 h; Fig. 4 uses new-RNA calls) gains an intronic (in an intron, not an internal exon), tandem 3′ UTR, alternative-last-exon or read-through site, with both the gained and the lost site supported and the two sites together at the read floor in each compartment. For each compartment, we summed reads at the gained and the lost site over these genes, as a share of the library's reads, in the total RNA of all six dishes per arm, and compared them as auxin/vehicle (Fig. 5D, diamonds; lines, the median of the per-gene ratios). Supplemental Fig. S8C compares each gene's shift, the log2 auxin/vehicle of its gained/lost read ratio, between the two compartments; a gene shifted toward the gained site in a compartment when this value was above 0. Its Spearman $\rho$ correlates the nucleus of one replicate's dishes with the cytoplasm of the other's (mean of both pairings).

*Fraction new, control isoforms and PCA (Fig. 5C,E; Supplemental Fig. S8A).* Fraction new per dish (Fig. 5E) is new reads as a share of the library's reads. After a 1 h label, 22–41% of the cytoplasmic new RNA in every dish was label background (the fraction new the estimator assigns to unlabeled cytoplasm libraries at that dish's labeled conversion rate), against 8–18% after a 2 h label; auxin–vehicle comparisons of new RNA (Fig. 5C,E) therefore use the 2 h label only, and the cytoplasm of 1 h dishes is shown as open points. The control of Fig. 5C is an intronic site relative to another intronic site of the same gene. Supplemental Fig. S8A is a principal component analysis of log2(counts per million + 1) over the 10,117 genes with more than 100 reads summed over the 24 libraries analyzed.

### Supplemental Figures

#### Supplemental Figure S1

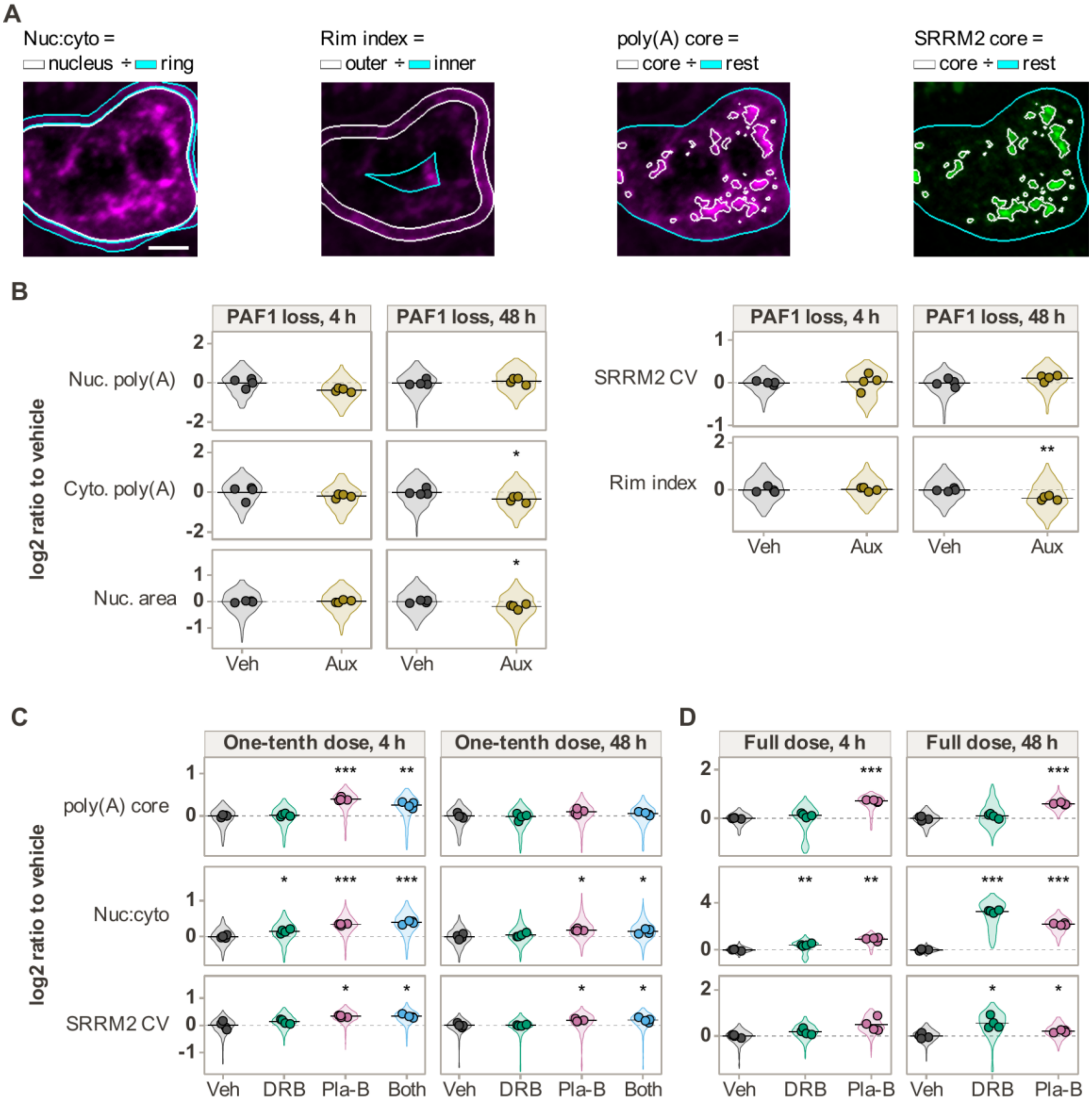


**Supplemental Figure S1. Subcellular poly(A) RNA and SRRM2 distribution after transcriptional perturbation.** (*A*) Regions compared for imaging metrics. Nuc:cyto, mean poly(A) (magenta) in the nucleus over a ring 0.22-1.30 µm outside it; rim index, mean poly(A) in the outer over the inner fifth of the nuclear radius; speckle-core poly(A) and SRRM2, mean poly(A) and SRRM2 (green) in the SRRM2-high core (the brightest 10% of SRRM2 pixels) over the rest of the nucleus. Scale bar, 5 µm. (*B-D*) Per-nucleus measurements, as log2 ratio to the same-day vehicle: PAF1-AID cells after auxin (*B*); wild-type cells after one tenth of the full dose of DRB (10 µM), Pla-B (2.5 nM) or both (*C*), or after full doses of DRB (100 µM) or Pla-B (25 nM) (*D*). Violins, nuclei; filled circles, replicate medians ($n = 4$ per arm; bars, their mean). Statistics as in Fig. 1.

### Supplemental Figure S2

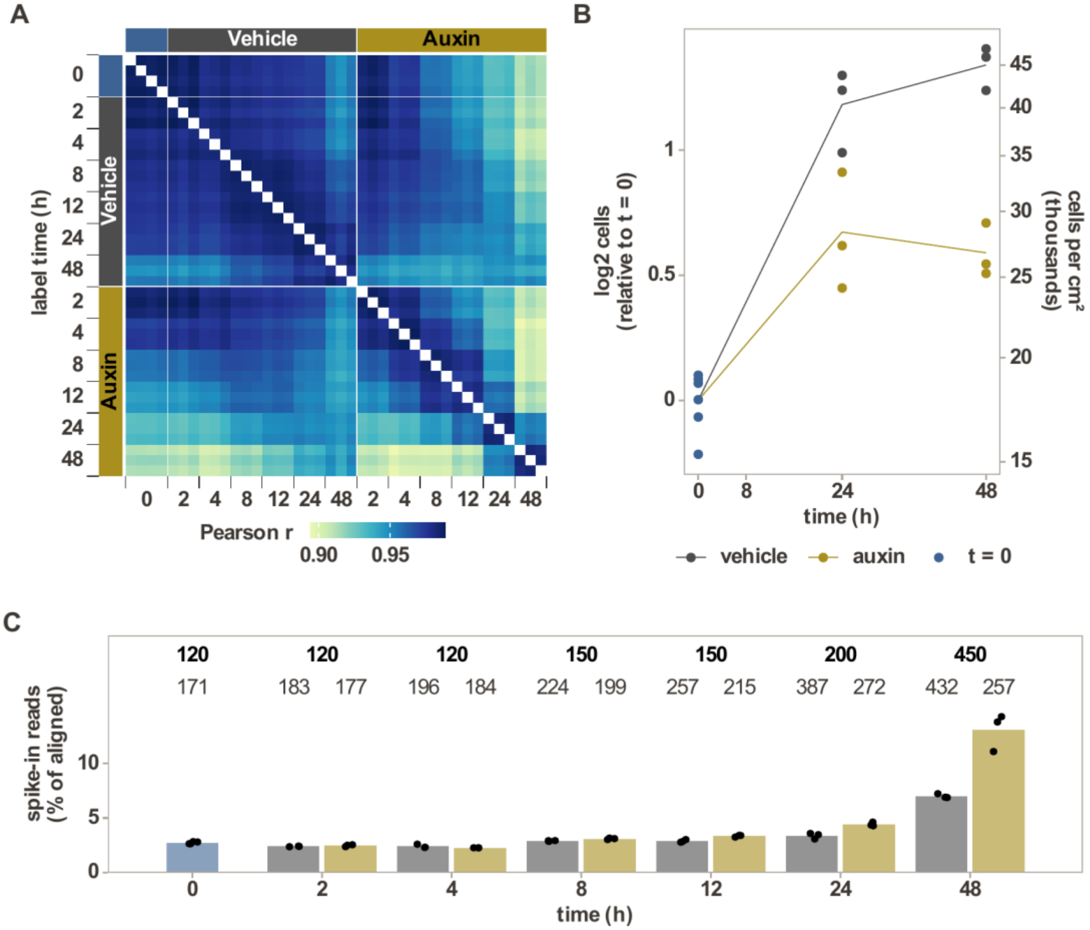


**Supplemental Figure S2. Library and per-cell scale quality control.** (*A*) Pearson correlation between every pair of SLAM-seq libraries, log2(counts per million + 1). (*B*) Cell number relative to t = 0 in the growth experiment; points, single wells (Methods). (*C*) *K. lactis* spike-in reads as a percentage of aligned, deduplicated reads; bars, mean per arm and harvest; points, libraries ($n = 40$). Vehicle, dark gray; auxin, gold; untreated t = 0, blue.

### Supplemental Figure S3

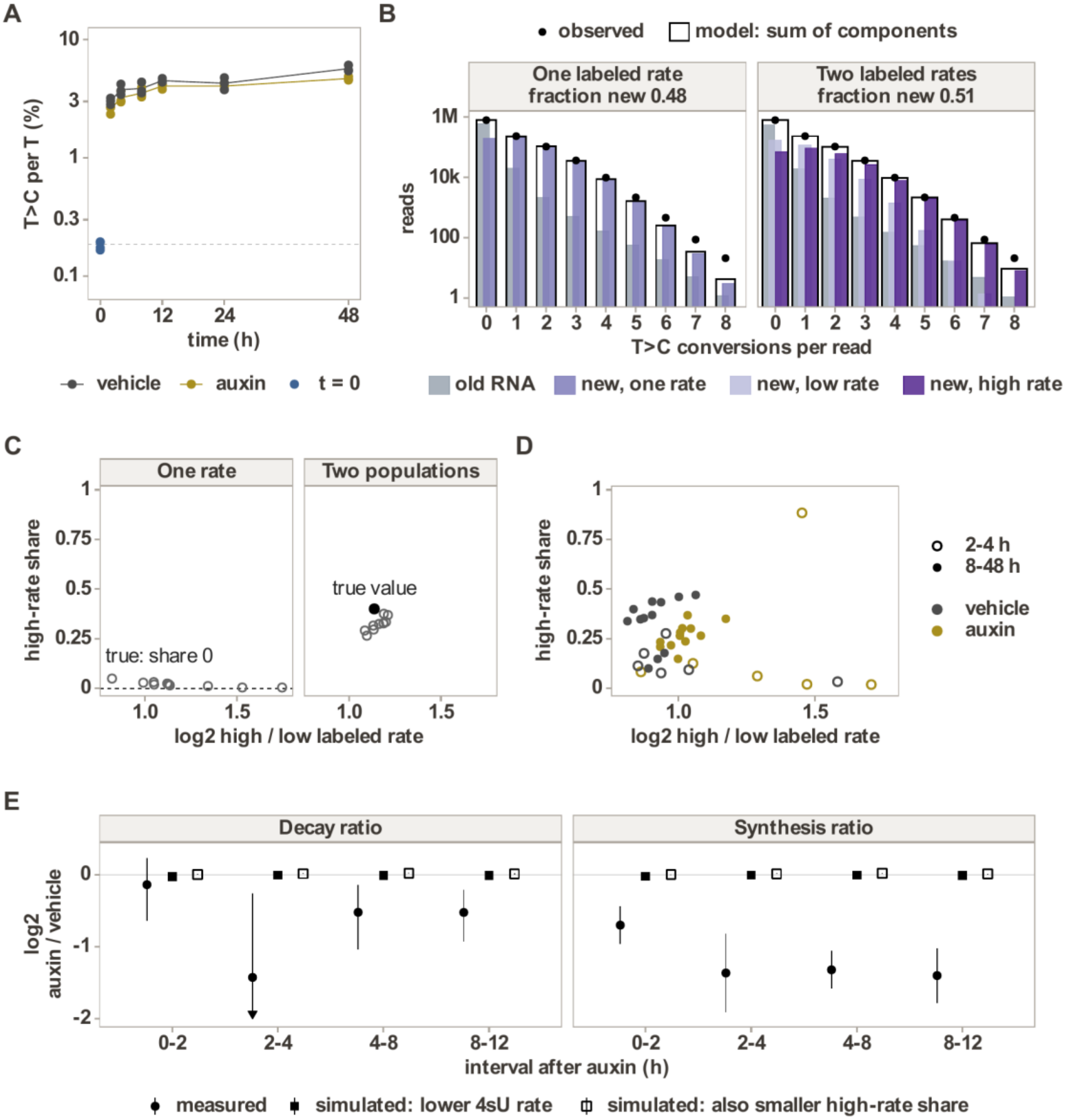


**Supplemental Figure S3. 4sU labeling quality control.** (*A*) T-to-C conversions per T in each library; points, libraries; lines, arm means; dashed line, background fitted on the t = 0 libraries (0.185%). (*B*) The fraction-new model fitted to one library: reads by number of T-to-C conversions, fitted with one labeled rate (*left*) or two (*right*). Bars, each component’s expected reads; outline, their sum; points, observed reads; strips, the share the model assigns to new RNA. Reads with 5 or more conversions: 2,755 observed, 1,949 predicted by the one-rate and 2,662 by the two-rate fit. (*C*) Known-truth libraries made from unlabeled reads with T-to-C conversions added under one uptake rate (*left*) or two uptake populations 2.2-fold apart with 40% of new reads at the high rate (*right*), each fitted with the two-rate model (10 libraries per truth): log2 ratio of the high to the low labeled rate against the share of new reads at the high rate. Open points, fits; filled point, true value; dashed line, true share under one rate (0, no second rate). (*D*) The two-rate fit of every real library ($n = 36$), axes as in *C*. Vehicle, dark gray; auxin, gold; t = 0, blue. (*E*) Decay (*left*) and synthesis (*right*) ratios, log2 auxin/vehicle, per interval, measured (as in Fig. 2F,G) and in libraries simulated with each arm’s 4sU uptake but equal synthesis and decay ($n = 10$ per arm; filled squares, 4sU uptake at auxin-like levels with 40% of new reads at the high rate; open squares, 25%; Supplemental Methods). Bars, 95% intervals.

### Supplemental Figure S4

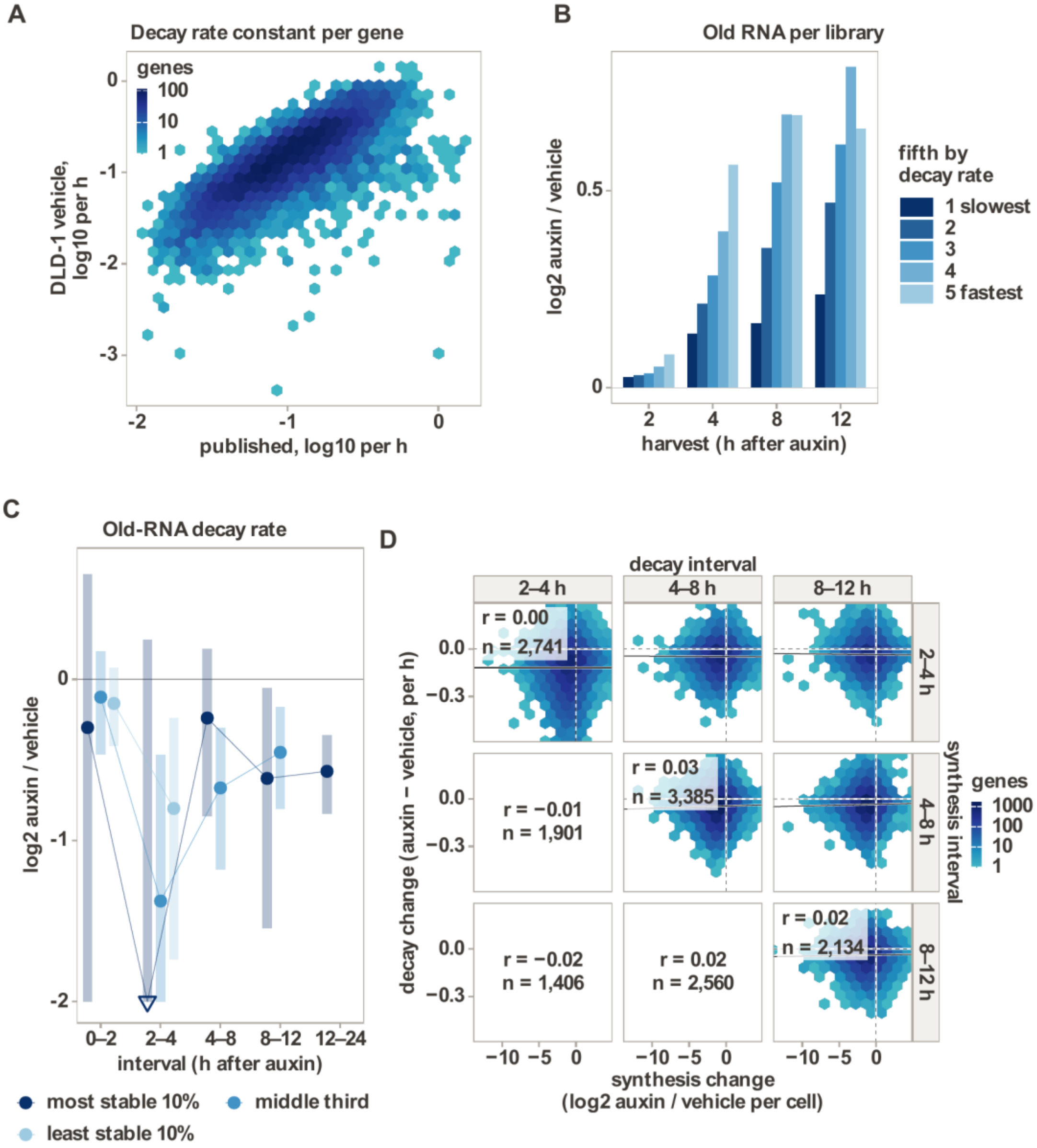



**Supplemental Figure S4. Slower decay holds without fitted rates and across stability classes.** (*A*) Vehicle decay rate constant per gene against published rates (mean over 13 human cell lines; Vock et al. 2026) for 6,464 genes; hexagons, genes (log color scale); Spearman $\rho = 0.76$. (*B*) Old RNA per library, auxin/vehicle, at each harvest, in fifths of genes ranked by published decay rate; bars, the median gene of each fifth. Equal decay predicts bars of equal height within a harvest; slower decay in auxin predicts bars that grow with decay speed (Supplemental Methods). (*C*) Decay ratio of old RNA (as in Fig. 2F) per interval, for the most stable 10% (17-81 h; 975 genes), middle third (3.7-8.2 h; 3,247) and least stable 10% (0.3-1.6 h; 975) of genes by published half-life (dark to light blue). Bars, 95% intervals (delete-one-library jackknife). (*D*) Per-gene synthesis change in one interval (log2 auxin/vehicle per cell) against decay change (auxin minus vehicle decay rate constant, per h) in the same or a later interval, each from different libraries (Supplemental Methods); rows, synthesis interval; columns, decay interval. Solid line, least-squares fit; dashed lines, no change; Pearson r.

**Supplemental Figure S5**

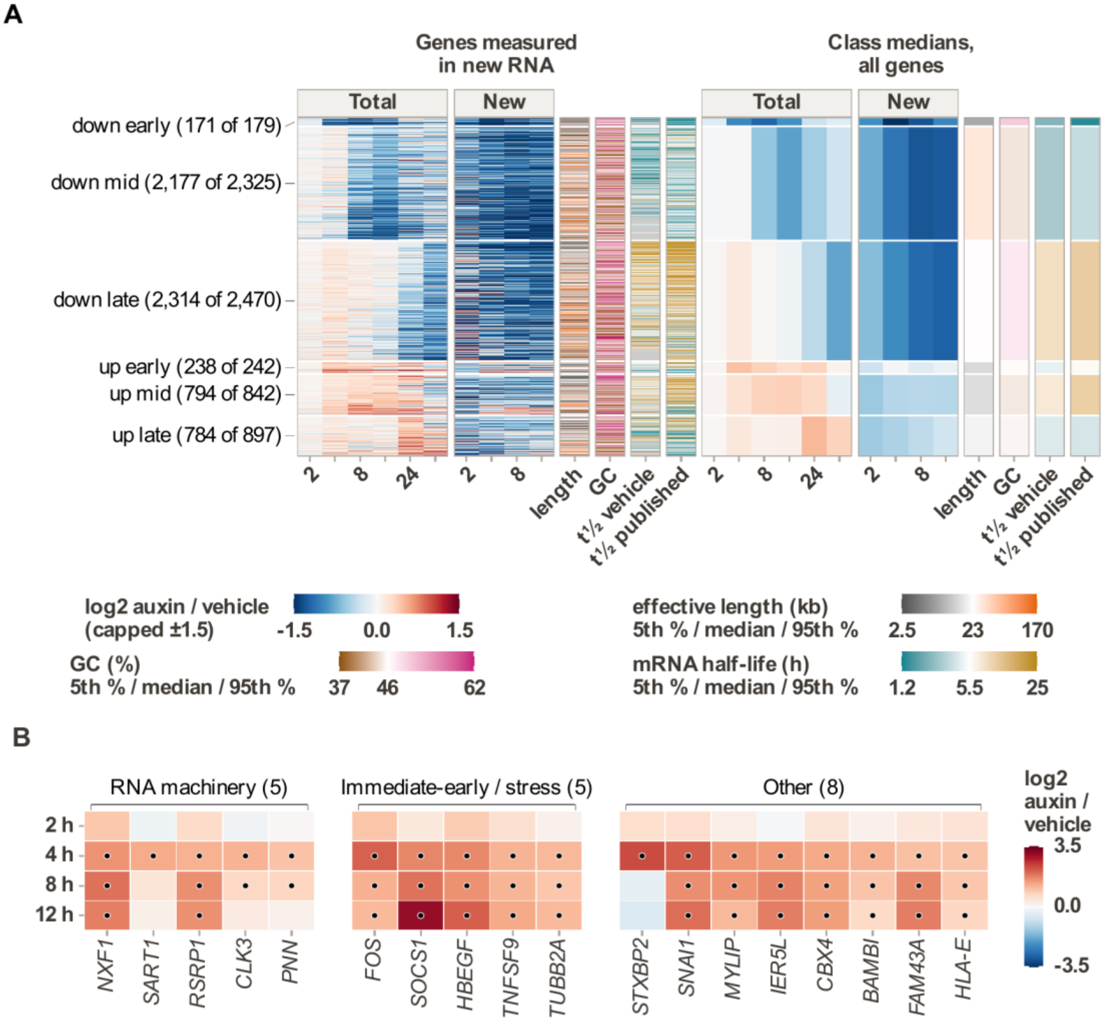


**Supplemental Figure S5. Total RNA follows different dynamics from newly made RNA after PAF1 loss.** (*A*) Genes classed by direction (lower or higher in auxin) and time of the first differential expression call of their total RNA per cell (early, 2-4 h; mid, 8-12 h; late, 24-48 h; tests as in Fig. 2E; 6,955 genes). *Left*, genes measured in new RNA at every harvest (6,478 of the 6,955); log2 auxin/vehicle of total RNA per cell (2-48 h) and of new RNA per cell (2-12 h); effective length (as in Fig. 3C), GC content, and mRNA half-life in vehicle (this study) and published (Vock et al. 2026). *Right*, class medians. (*B*) Genes whose new RNA per cell is called higher in auxin at 4 h by ≥ 2-fold ($n = 18$; marked in Supplemental Table S1), in three response groups (Supplemental Methods).

### Supplemental Figure S6

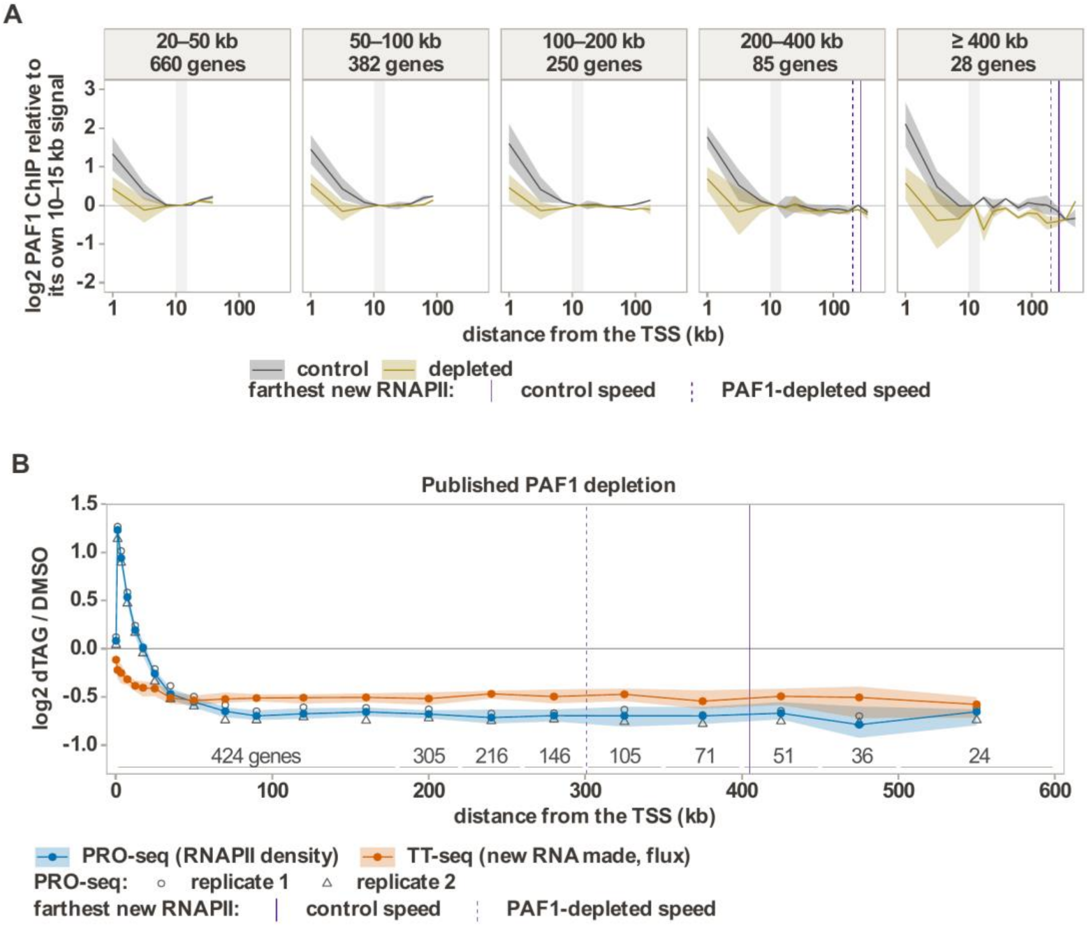


**Supplemental Figure S6. PAF1 leaves elongating RNAPII, and the early loss of transcription is front-loaded.** (*A*) PAF1 ChIP along genes in DLD-1 PAF1-AID cells (Aoi et al. 2022; the same cell line as this study) after 120 min of auxin (gold) or in control (dark gray), log2 relative to each gene’s own mean 10-15 kb past the TSS (light gray band); per-gene scaling shows profile shape only. Line, mean over two replicates of the median gene; ribbon, ± SD over replicates. Purple lines, the run-on front at 120 min, as in Fig. 3C. (*B*) Published PAF1 depletion (Wang et al. 2022; dTAG degron in DLD-1 cells, 3 h, relative to

DMSO): PRO-seq (RNAPII density) and TT-seq (new RNA; orange). Line, median gene; band, 95% gene-bootstrap interval; numbers, genes per window. Purple lines, the run-on front at 180 min, as in Fig. 3C.

### Supplemental Figure S7

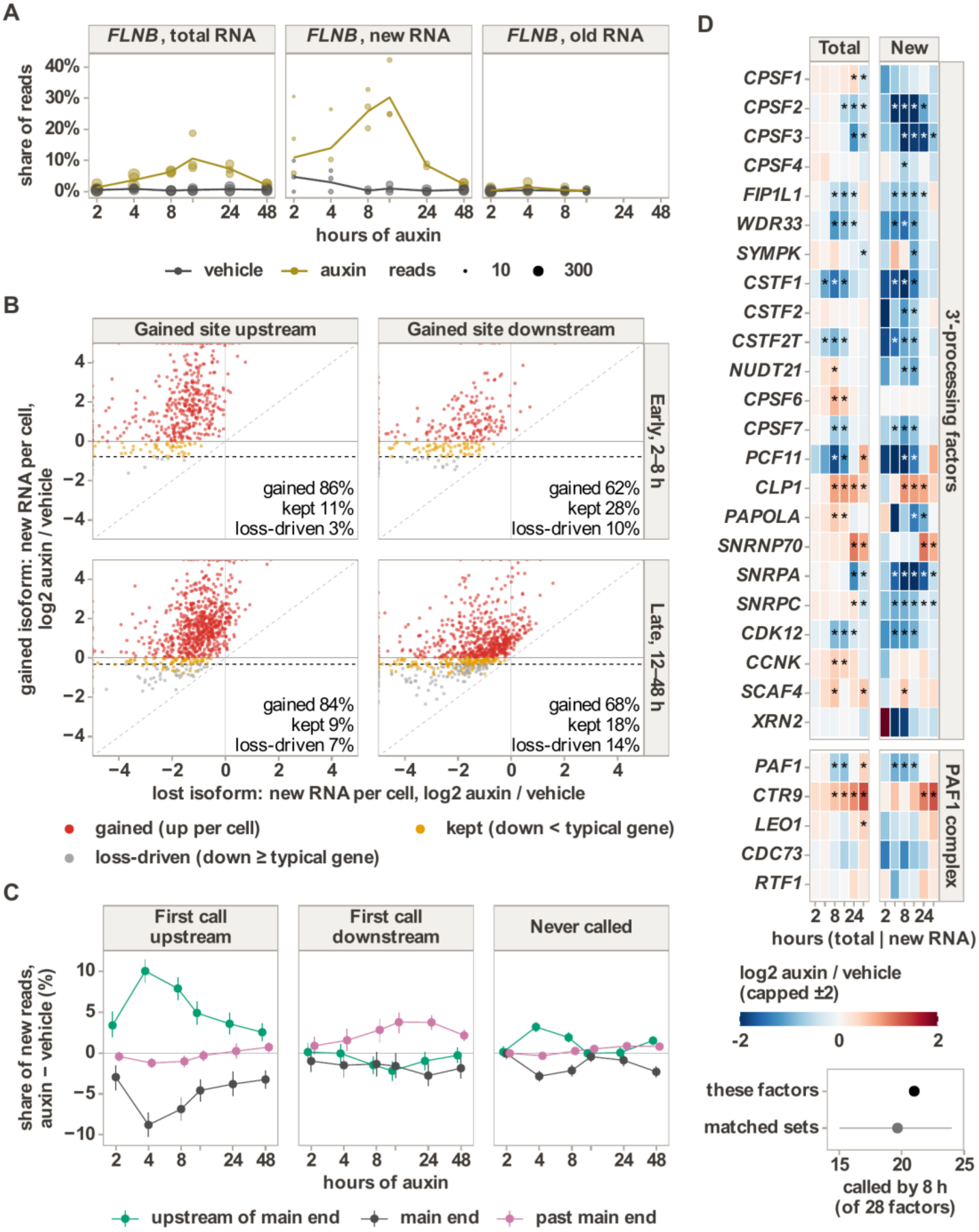



**Supplemental Figure S7. Most 3′-end shifts gain the variant isoform.** (*A*) Share of the reads of *FLNB* (Fig. 4B) that end at its gained intragenic site, in total, new and old RNA; points, libraries; lines, read-weighted arm means. (*B*)

New RNA per cell, log2 auxin/vehicle, at the lost and the gained site group of every new-RNA APA call (2,457 calls in 1,601 genes). Dashed black line, change in new RNA per cell of a typical gene (Supplemental Methods); gray dashed line, equal change; calls beyond the axes are drawn at the edge. (*C*) Share of new reads ending upstream of (green), at (dark gray) or past (pink) each gene’s main 3′ end, in genes grouped by their first new-RNA APA call (upstream, 685-832 genes per harvest; downstream, 578-771; never called, 3,289-5,066). Points, estimates; bars, 95% gene-bootstrap intervals. (*D*) Log2 auxin/vehicle per cell of the mRNAs of 23 3′-processing factors (*top*) and 5 PAF1-complex subunits (*bottom*), in total and new RNA at each harvest (every other one labeled); $q < 0.05$. Bottom strip, factors called by 8 h (black) and the number expected from 10,000 expression-matched random gene sets (gray, mean and 95% range).

### Supplemental Figure S8

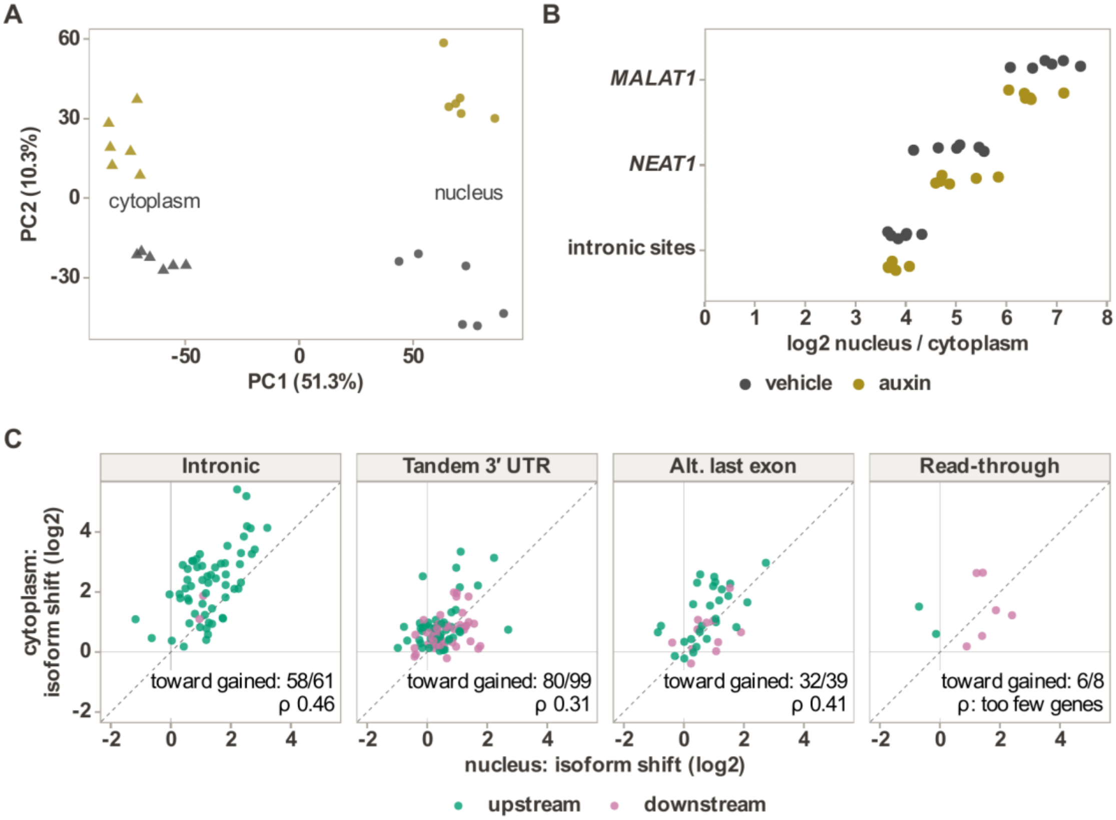



**Supplemental Figure S8. Fractionation quality control.** (*A*) Principal component analysis of fractionation SLAM-seq libraries. (*B*) Nucleus/cytoplasm ratio per dish (log2) of the nuclear RNAs *MALAT1* and *NEAT1* and of the share of reads ending at intronic sites, for the 12 dishes analyzed; points, dishes. (*C*) Log2 fold change in gained/lost site ratio by compartment at the genes of Fig. 5D (intronic, 61; tandem 3′ UTR, 99; alternative last exon, 39; read-through, 8); points, genes; green, upstream shift; pink, downstream; dashed line, $y = x$; *Spearman ρ for* classes of at least 20 genes (Supplemental Methods).

### Supplemental Tables

Supplemental Tables S1-S4 are provided as separate Excel files (Supplemental_Table_S1.xlsx to Supplemental_Table_S4.xlsx); the first sheet of each defines its columns.

**Supplemental Table S1.** Genes whose new RNA per cell is called higher in auxin at 4, 8 or 12 h (226 genes; DESeq2, $q < 0.05$): harvests at which each is called, the first call and later course, log2 auxin/vehicle of new and total RNA per cell at every harvest, response group and RNA-regulator annotation (31 genes). The 18 genes of Supplemental Fig. S5B are marked.

**Supplemental Table S2.** Libraries of the progressive-labeling time course (40) and the fractionation experiment (36): experiment, fraction, arm, label and harvest time, replicate, whether the library entered the analysis, read counts at each processing step, spike-in amount and share, and the contamination screen, and T-to-C conversion rates.

**Supplemental Table S3.** Checks of the decay estimator: settings of the decay changes planted in the real reads, and the response slope per interval (the share of each planted change recovered; Supplemental Methods).

**Supplemental Table S4.** Software and versions used in the analyses. Package versions for every software environment are listed at zenodo at doi: [TBD].
